# SAPPHYRE: Protein-guided recovery of phylogenomic loci from fragmented and low-coverage sequencing data

**DOI:** 10.64898/2026.11.27.769749

**Authors:** Kevin M. Moran, Ashton J. Pooley, Michael D. Valentine, Jeffrey H. Skevington, Christoph Mayer, Duane D. McKenna

**Affiliations:** University of Memphis, Memphis, TN, USA; College of Science and Engineering, Flinders University, Adelaide, SA, Australia; Hillsborough College, Tampa, FL, USA; Zoologisches Forschungsmuseum Alexander Koenig, Bonn, Germany

## Abstract

Short-read libraries retain phylogenomic signal even when sparse coverage and fragmentation prevent complete gene reconstruction. SAPPHYRE places translated reads in shared protein alignment coordinates and reconstructs coding loci without assembly. Across a published 210-library benchmark of nine metazoan genera, SAPPHYRE produced a median 1.59 times the gap-free alignment length of the strongest of eight comparators per dataset, filled 2–22 percentage points more of each gene-by-individual matrix and built per-locus alignments 22 times faster than Read2Tree. At 200 loci per dataset, SAPPHYRE resolved more delimited morphospecies with strong branch support than any other coding-only workflow. At 0.31× coverage, SAPPHYRE recovered a median 541 loci and 103 kb of coding sequence per specimen without species misplacement once paralogs flagged in full-depth libraries were excluded. An optional mode anchored intronic and flanking sequence onto coding loci. Protein-guided reconstruction unlocks denser phylogenomic matrices from existing short-read archives and shallow genome skims without additional sequencing.

---

Target-capture datasets, shallow genome skims and historical short-read libraries routinely retain homologous coding fragments even when sparse or uneven coverage prevents their assembly into complete genes. Because phylogenomic inference relies on homologous alignment positions across individuals rather than intact genes assembled separately in every specimen, contig-first workflows can fail to recover homologous sequence when sparse coverage prevents sufficiently continuous assembly.

Established workflows recover target loci by assembly or by mapping. Assembly-based workflows assemble contigs either from all reads before identifying orthologs, as in PHYLUCE (1), or from reads first recruited to each target, as in HybPiper (2); Orthograph (3) assigns contigs from assemblers such as Trinity (4) to orthologous groups, and IBA (5) assembles loci from iteratively baited reads. Mapping-based workflows align reads to nucleotide references, using BWA (6) or, in Read2Tree (7), coding sequences of multiple reference taxa. Assembly breaks down when coverage gaps interrupt contigs, and nucleotide mapping falters as divergence erodes read similarity to the references. Reference protein alignments offer a more divergence-tolerant coordinate system. Because amino-acid homology decays more slowly than nucleotide identity, translated reads spanning only part of an exon can be placed directly onto shared alignment columns. Disconnected fragments then contribute the columns they cover instead of dropping out when contig assembly fails.

Heightened recruitment sensitivity brings countervailing risks: cross-contaminants, divergent paralogs and misaligned fragments can enter matrices alongside genuine homologs. Differences in how pipelines encode heterozygous sites can also skew parsimony-informative site counts. Evaluating high-sensitivity recovery requires pairing completeness metrics with strict tests of sequence attribution, paralog interference and phylogenetic accuracy across controlled reductions in read depth and length.

Here we introduce SAPPHYRE and test whether protein-guided reconstruction increases usable phylogenomic recovery across the published 210-library, nine-genus metazoan benchmark of Dietz et al. (8). Using this published benchmark allows comparison against previously reported workflow outputs without rerunning or retuning those seven pipelines, while providing dense within-genus species sampling with challenging genomic architectures, including ancestral whole-genome duplication in spiders (*Stygopholcus*) and large, repeat-rich genomes in frogs (*Rana* and *Discoglossus*). Against eight assembly- and mapping-based workflows, we quantify clean sequence recovery, attribution accuracy and species-level resolution, test placement in beetle (*Pleophylla*) genome skims degraded down to 0.31× coverage, and demonstrate anchored recovery of adjacent intronic and flanking sequence.

## Results

### Coding sequence reconstruction in protein alignment coordinates

SAPPHYRE places translated reads at the corresponding positions of a reference protein alignment before reconstructing each individual’s coding sequence (Figure 1). Overlapping reads are compared in shared alignment coordinates; where reads conflict, alternative local contigs compete for support against the reference amino-acid profile, and reads backing lower-scoring contigs are removed before recomputing the consensus. Per-individual sequences are then merged across taxa, screened for cross-dataset carryover and refined when a contig fits another position within its locus better (Online Methods).

**Figure 1.**
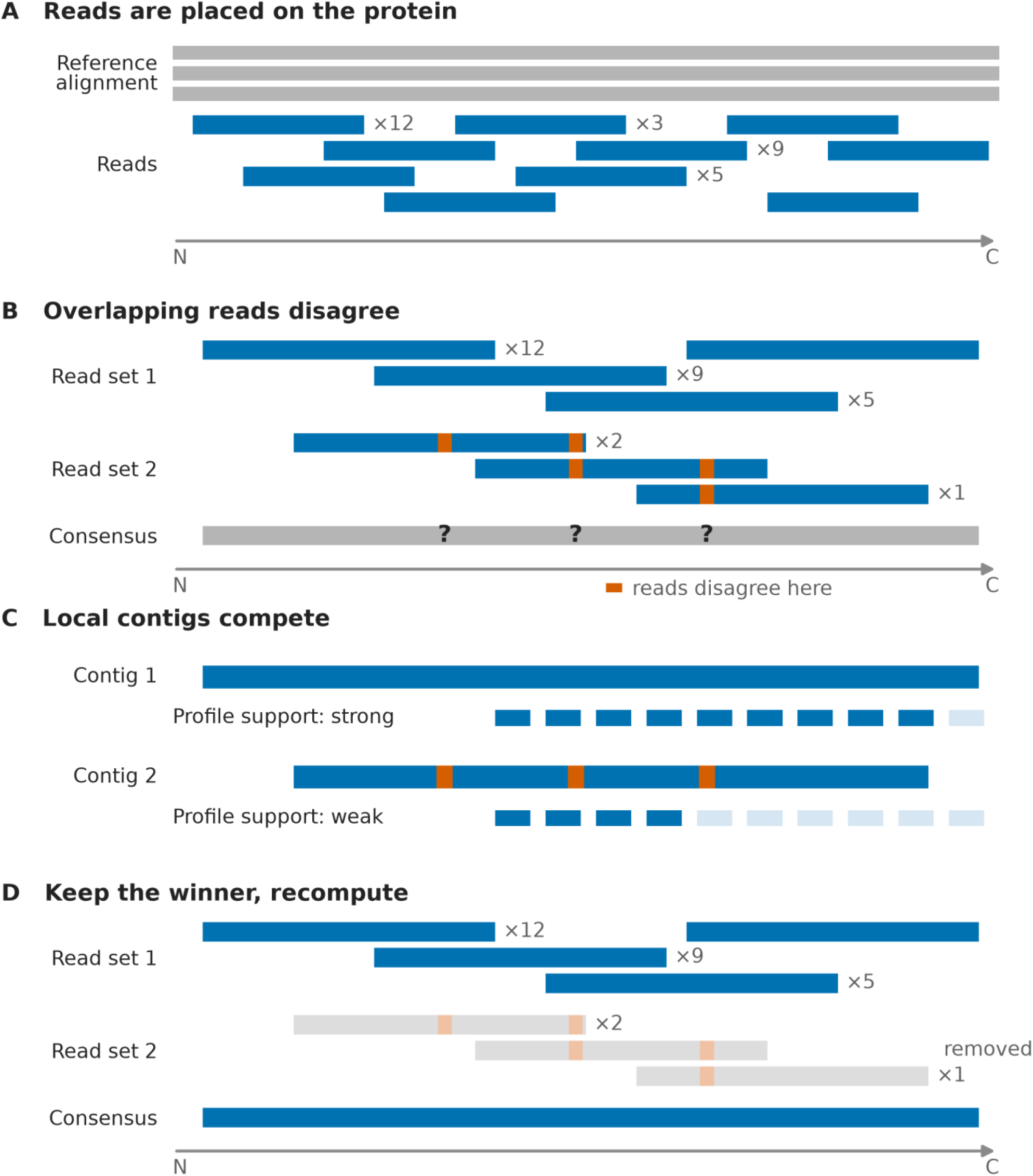
Partial coding reads share protein alignment coordinates. (A) Translated reads are placed in reference alignment columns and keep their duplicate counts. (B) Two sets of overlapping reads disagree at some columns, shown in orange. (C) Reads are assembled into local candidate contigs, which are scored against the reference profile. (D) Reads of the losing contig are removed and the consensus is recomputed.

### Increased matrix occupancy across nine phylogenomic datasets

To evaluate recovery without re-tuning comparator pipelines, we reanalyzed the nine-genus benchmark of Dietz et al. (8) across beetles, centipedes, wasps, flies, butterflies, spiders and frogs on their 978-locus metazoan single-copy ortholog panel. We compared SAPPHYRE, run with cross-dataset contamination screening (CONTAM) and coordinate refinement (refine) unless noted otherwise, against BWA mapping, Trinity+Orthograph+BWA, Orthograph+hmmalign, IBA, HybPiper, PHYLUCE, Orthograph+PHYLUCE and Read2Tree. We measured recovered loci, alignment length and parsimony-informative sites in both full matrices and strictly gap-free columns shared by every individual (Figures 2 and 3; Extended Data Table 1), prior to applying the uniform attribution filter evaluated below.

**Figure 2.**
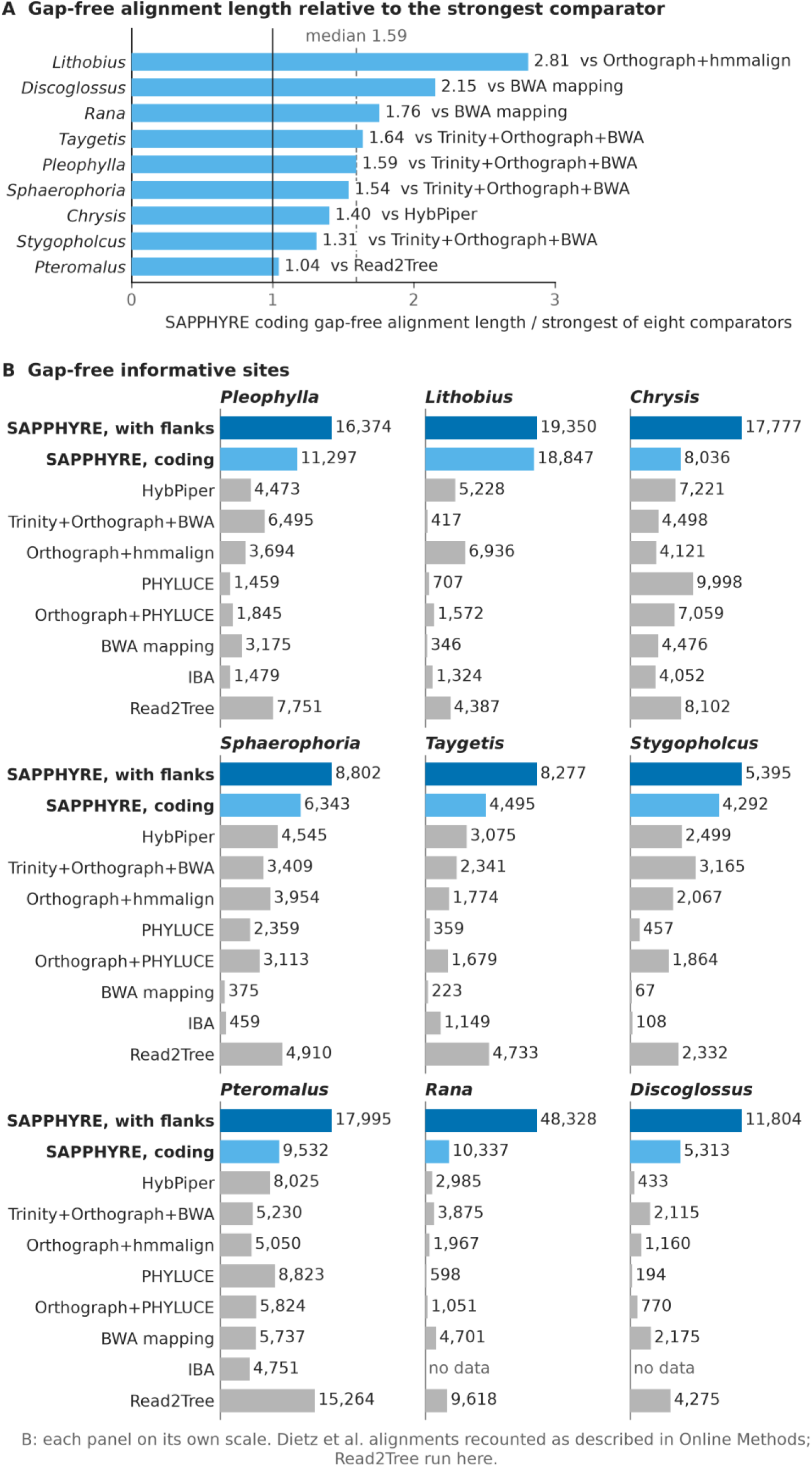
Gap-free recovery in nine datasets. (A) SAPPHYRE coding gap-free alignment length divided by that of the strongest of the eight comparators in each dataset, the seven pipelines of Dietz et al. (8) and Read2Tree (7); labels name the strongest comparator. Solid line, equal length; dashed line, median. (B) Informative positions shared across all individuals. Bars give SAPPHYRE with the optional flanks mode, SAPPHYRE coding sequence (CONTAM + refine) and the seven comparator pipelines recounted from the alignments of Dietz et al. (8) as described in Online Methods, with corrections to their Table S5, and Read2Tree (7), run here with the same reference taxa. Each panel has its own scale. IBA has no data for *Rana* and *Discoglossus*. Loci, gap-free length and total informative sites per pipeline are in Supplementary Figures S3–S5.

**Figure 3.**
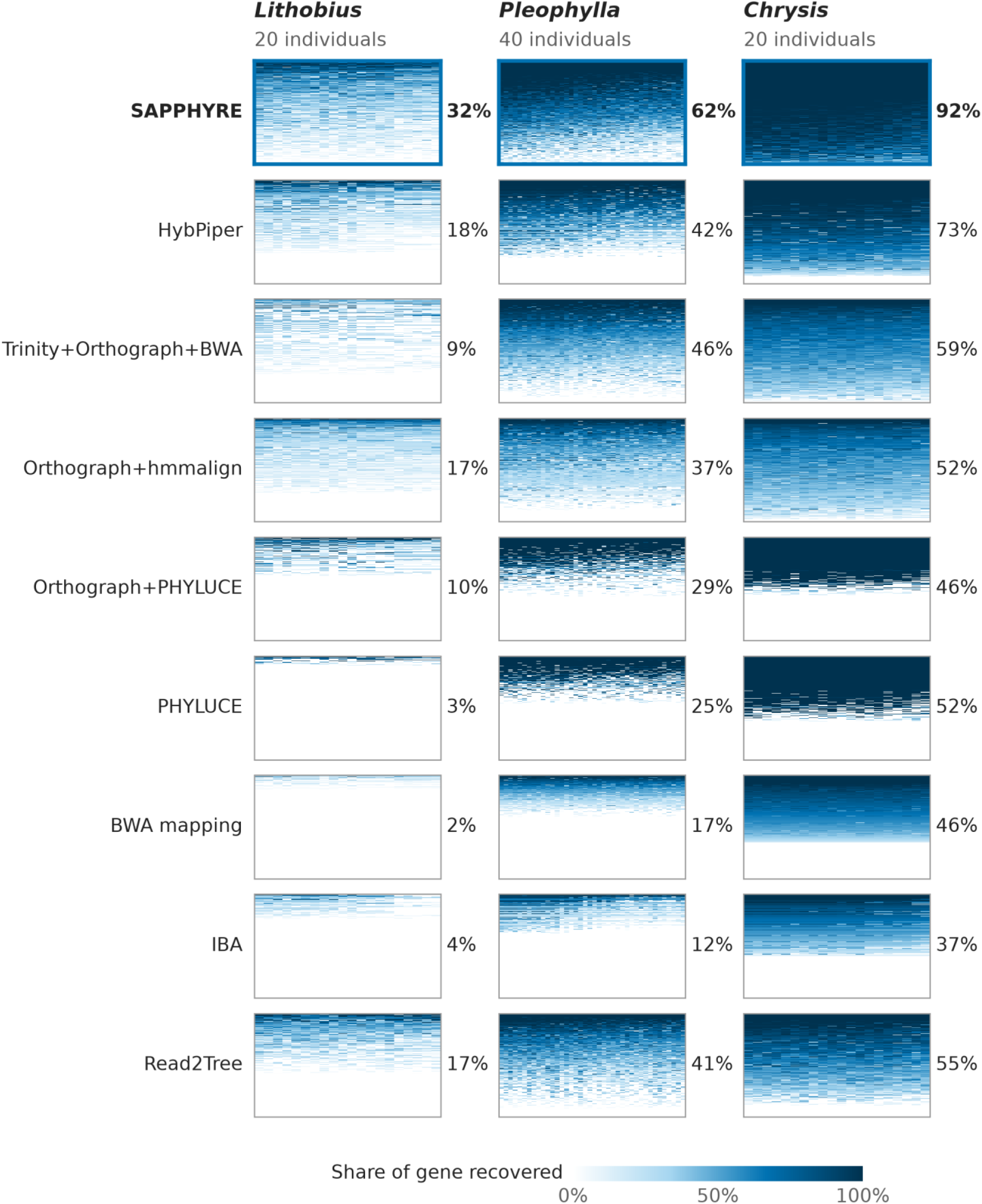
Coding matrix recovery from the same reads, for datasets with the lowest, median and highest SAPPHYRE fill. Each panel shows one pipeline on one dataset, with loci as rows sorted by mean recovery and individuals as columns. Color gives the share of a locus’s expected coding length recovered for an individual, in columns held by at least three individuals. Percentages give mean fill across 978 loci. SAPPHYRE is outlined in blue. The other six datasets are in Supplementary Figures S1 and S2.

SAPPHYRE’s largest and most consistent gains occurred in strictly gap-free columns comparable across every individual in a genus. SAPPHYRE recovered the longest gap-free alignment and the most gap-free loci in all nine datasets. Gap-free length was a median 1.59 times that of each dataset’s strongest comparator, with 27 to 179 additional gap-free loci (Figure 2A; Extended Data Table 1). Gap-free informative sites exceeded all comparators in six of nine datasets (median ratio 1.24). PHYLUCE was higher in *Chrysis*, and Read2Tree in *Taygetis* and *Pteromalus* (Figure 2B). Gene-by-individual matrix occupancy reached 32 to 92% of expected coding length with SAPPHYRE, exceeding the best comparator in every dataset by 2 to 22 percentage points across both well-covered and sparse libraries (Figure 3; Supplementary Figures S1 and S2).

Across full alignments, SAPPHYRE recovered the most loci in every dataset, including 977 of 978 targets in *Pleophylla* and *Chrysis*, and produced a median 1.50 times the total alignment length of each dataset’s strongest comparator. The ratio reached 2.27 in *Stygopholcus* (Extended Data Table 1). Requiring at least 300 alignment columns held by three or more individuals widened SAPPHYRE’s median locus-count lead from 1.13-fold to 1.34-fold (Supplementary Table S16; Supplementary Figure S6). Raw parsimony-informative site totals showed the opposite trend: Read2Tree reported more raw informative sites in every dataset except *Lithobius*, most of them on short segments (Figure 4). The median SAPPHYRE-to-best-comparator ratio was 0.49. Overall, SAPPHYRE ranked first in 24 of 27 gap-free comparisons and 43 of 54 comparisons across all six recovery measures (Extended Data Table 1).

**Figure 4.**
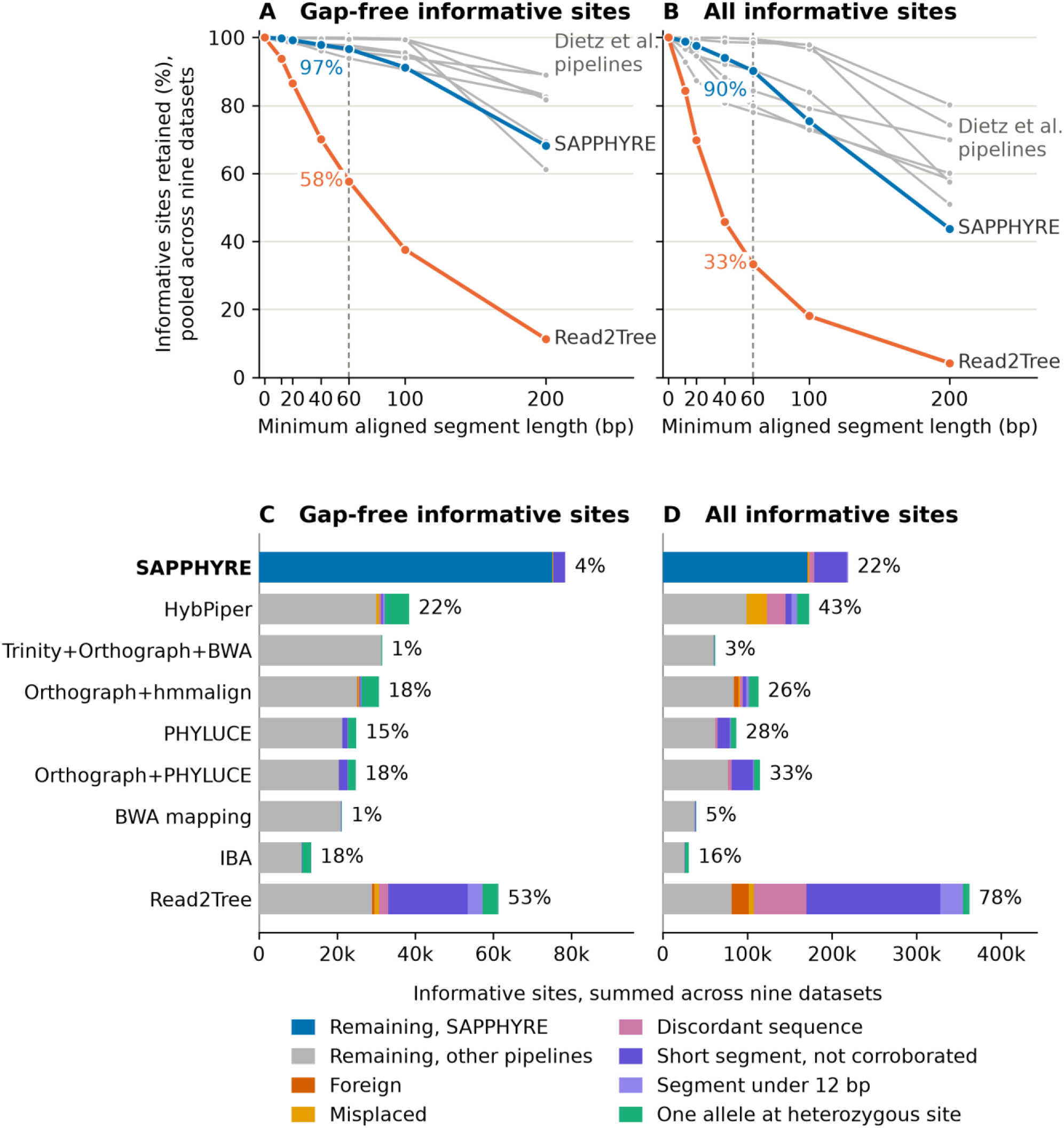
Short aligned segments and sequential masking. (A, B) Share of informative sites retained when aligned segments shorter than a minimum length are masked, pooled across nine datasets, in columns gap-free before masking (A) or held by at least three individuals (B). Segments are uninterrupted stretches within alignment rows. Dashed line, 60 bp; markers, tested lengths. Blue, SAPPHYRE; orange, Read2Tree; gray, pipelines of Dietz et al. (8). (C, D) Gap-free (C) and all (D) informative sites removed by six sequential masks, summed across nine datasets: (1) foreign, (2) misplaced and (3) discordant sequence from the attribution test; (4) segments of 12 to 99 bp not corroborated by the same specimen in another pipeline; (5) segments under 12 bp; (6) single alleles at heterozygous sites. Each site is counted under the first step that removes it, and percentages give the share lost across all six steps. Discordant sequence is kept in the cleaned counts reported elsewhere. Panels C and D have separate scales. Details are in Online Methods and Supplementary Note 3; values by dataset for steps 1 to 3 are in Supplementary Table S11.

Read2Tree (7) maps reads directly to reference coding sequences and calls the most frequent base at each position. We ran version 0.1.5 at default settings across the same 210 libraries, 65 reference taxa and 978 loci (Online Methods). We used this version because it matches the configuration of Read2Tree’s published benchmarks and recovered substantially more sequence than v2.0.1 under the conditions tested here (Online Methods; Supplementary Note 3). It recovered 565 to 969 loci per dataset against 910 to 977 for SAPPHYRE (Supplementary Figure S3; Supplementary Table S15). With four threads per library and four libraries at once, Read2Tree’s per-library run times sum to 58.1 h for the 210 libraries, including its merge step. SAPPHYRE, run the same way, took 2 h 39 min from read preparation through reconcile, the step that produces per-locus alignments equivalent to Read2Tree’s merge, excluding the optional Kraken 2 screen (42 min) and post-alignment screening and refinement.

Masking aligned segments shorter than 60 bp retained just 58% of Read2Tree’s gap-free informative sites pooled across the nine datasets, compared with 97% for SAPPHYRE and 94 to 100% for the workflows of Dietz et al. (8); across all informative sites, retention was 33%, 90% and 78 to 100%, respectively (Figure 4A, B). Within columns that were gap-free before masking, removing short segments (12 to 99 bp) whose scored allele lacked corroboration from the same specimen in another workflow removed 22 to 46% of Read2Tree’s gap-free informative sites per dataset, versus 2 to 7% for SAPPHYRE (Supplementary Note 3). Most uncorroborated segments were too short for the gene-profile and genomic-position checks, so they were neither supported nor contradicted externally. Among longer segments (200 bp or more) recovered by only one workflow across the five datasets with a same-genus genome, 85% of SAPPHYRE’s bases (9.0 Mb) passed both external checks and 0.4% failed both, whereas 0% of Read2Tree’s bases (0.12 Mb) passed both and 95% failed both (Supplementary Note 3). Read2Tree also extended past the ends of SAPPHYRE’s rows in 0.04 Mb of sequence. Of this, 72% passed both checks and 0.6% failed both.

### Genome skims retain phylogenomic loci far below onefold coverage

We progressively degraded eight *Pleophylla* low-coverage genome libraries (9), using the independent species delimitations from that study to test phylogenetic placement. With all reads, at a median estimated genome coverage of 7.8×, SAPPHYRE recovered 953 of 954 target loci and a median 886 kb of coding sequence per specimen. After retaining 4% of read pairs, corresponding to a median estimated coverage of 0.31×, the eight genomes yielded a median 541 loci and 103 kb of coding sequence per specimen before exclusion of the paralog-prone loci used in the placement analyses (Figure 5). Here, locus recovery does not imply reconstruction of a complete gene (see Online Methods). At 0.31×, a median 416 loci per specimen kept at least 100 coding bases and 79 kept at least 300 (Supplementary Table S16; Supplementary Figure S7).

**Figure 5.**
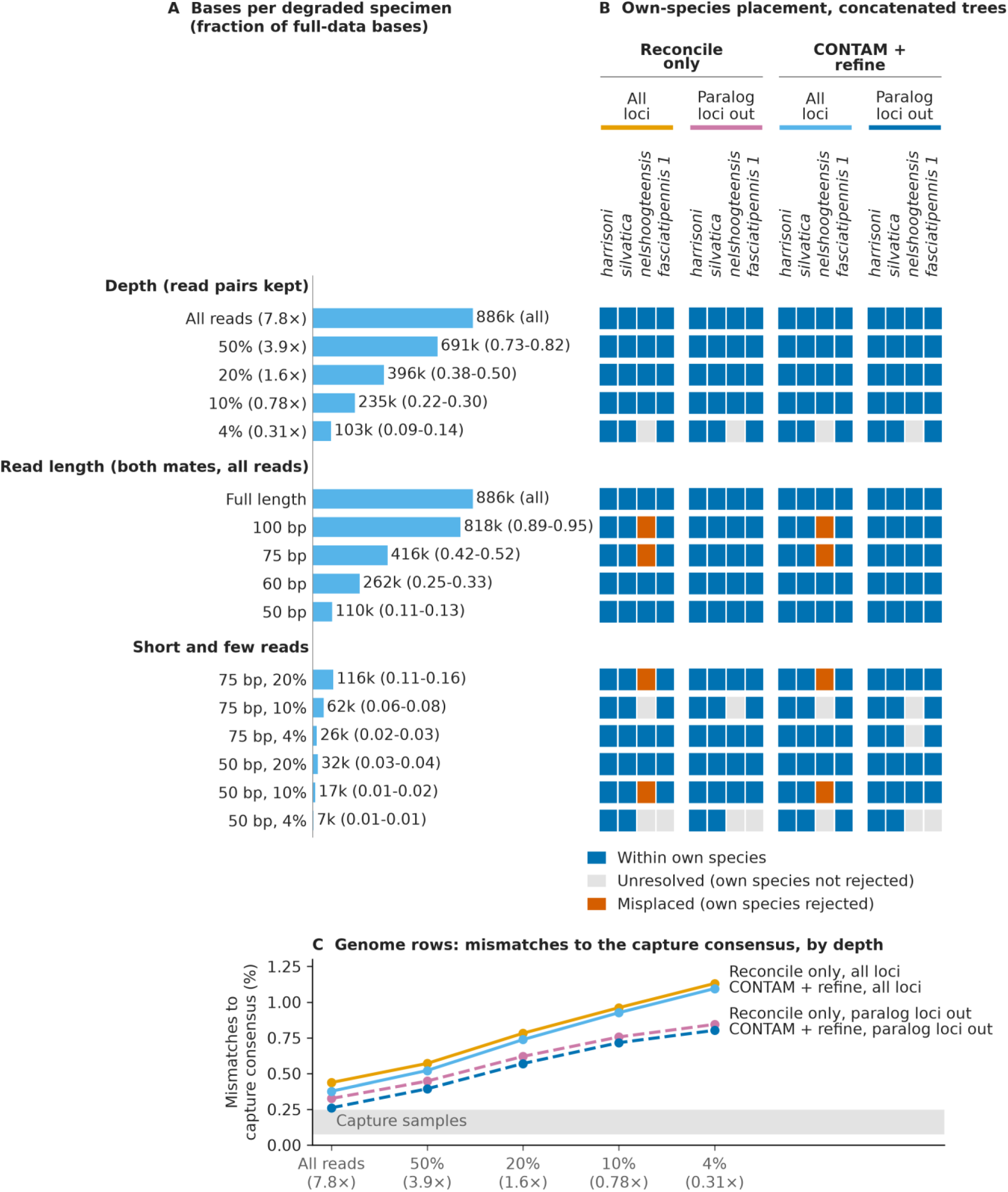
Coding sequence recovery and species placement at reduced depth and read length. Eight *Pleophylla* low-coverage genomes were degraded together, with all other samples at full data: read pairs subsampled (depth), both mates trimmed with all reads kept (read length), and both combined. (A) Median bases per degraded specimen in the concatenated matrix with CONTAM + refine and all loci, with the range over specimens of the fraction of each specimen’s full-data bases in parentheses. Depth labels give the median genome coverage of the degraded specimens, from a genome size of 1.3 Gb (9). (B) Whether the degraded specimens of *P. harrisoni*, *P. silvatica*, *P. nelshoogteensis* and lineage 1 of *P. fasciatipennis* were placed within their species as delimited by Dietz et al. (9) in concatenated trees, unresolved (a placement within the species not rejected once branches below SH-aLRT 80 or ultrafast bootstrap 95 are collapsed), or misplaced (rejected); each species shows the worse of its two specimens. Column blocks give four treatments: reconcile only, or CONTAM + refine, each with all loci or with the 45 paralog-prone loci removed (paralog loci out). The last block, CONTAM + refine without paralog-prone loci, is the SAPPHYRE result. Trees use columns held by at least 50% of individuals. (C) Mismatches to the capture consensus of the four *P. nelshoogteensis* and *P. fasciatipennis* genome rows, pooled, at each depth and for each treatment. The band gives the range for target-enrichment samples tested the same way. Values are SAPPHYRE coding sequence on the 954-locus OrthoDB v10 panel.

Coding base recovery declined nonlinearly with read-pair subsampling. At 50% of read pairs (3.9×), specimens retained 73 to 82% of their full-depth bases, because much of the coverage at 7.8× was redundant. Trimming both mates to 100 bp kept 89 to 95% of full-depth bases. Very short reads had a disproportionate cost: 50-bp reads at 3.3× retained only 11 to 13%, well below full-length reads at 1.6× (38 to 50%; Figure 5).

In concatenated trees, after exclusion of 45 paralog-prone loci identified from the ten full-depth libraries, no degraded specimen was misplaced. Specimens of *P. harrisoni* and *P. silvatica* remained within their established species at every tested depth, read length and combination, and those of *P. fasciatipennis* lineage 1 at every one except 4% of 50-bp read pairs, where their placement was unresolved. Specimens of the more difficult *P. nelshoogteensis* remained within their species at every read length with all read pairs and at depths down to 10% of pairs (0.78×). At 4% of pairs, and with 75-bp reads at 10% or 4% of pairs or 50-bp reads at 4%, their placement was unresolved but not rejected. Two further replicate subsamples at each of 10% and 4% of read pairs placed every specimen within its species (Supplementary Methods). Even at 4% of 50-bp read pairs, *P. harrisoni* and *P. silvatica* remained correctly placed with a median 7 kb across 137 loci per specimen (Figure 5).

Phylogenetic instability in the genome skims traced to 45 paralog-prone loci: across the ten full-depth genome libraries, those 45 loci carried a second contig sharing less than 98% amino-acid identity with the primary contig in at least two libraries. Detecting such paralogs directly within shallow skims proved coverage-dependent: applied to the eight degraded genome libraries, the same rule flagged 11 of the 45 loci at 3.9× and none at 1.6× or below. With all loci retained, genome rows of *P. nelshoogteensis* and *P. fasciatipennis* differed from their capture consensus at 0.35 to 0.44% of sites, compared with 0.09 to 0.22% among capture samples tested the same way. Excluding the 45 loci lowered full-depth mismatches to 0.24 to 0.28%, whereas random 45-locus exclusions had no comparable effect. When the 45 paralog-prone loci were retained, degraded *P. nelshoogteensis* specimens were misplaced in four of the 14 degraded treatments and unresolved in three more, regardless of post-reconcile screening and refinement.

CONTAM + refine further reduced genome-row mismatches but did not improve these placements: in the 14 degraded sets, 52 of 56 species placements were within species after reconcile only, versus 51 after CONTAM + refine, once paralog-prone loci were excluded.

### Sequence attribution, placement and allele representation

High-sensitivity reconstruction also recruits cross-library carryover alongside target reads. Before CONTAM, cross-dataset foreign sequence accounted for 22.2% of SAPPHYRE’s raw informative sites overall and 48.2% in *Pleophylla*. CONTAM reduced the detected foreign share to 0.3% while retaining 94% of clean total informative sites and 99% of clean gap-free informative sites. Because our benchmark-wide attribution audit shares CONTAM’s final k-mer pass, we independently mapped sequences against the coding sequences of five same-genus reference genomes. Among CONTAM-removed sequences whose predicted donor dataset had a reference genome, 93.7% aligned (7,565 of 8,077), and 99.4% of those placed in the donor’s genome; among retained sequences in those five datasets, 96.1% aligned. CONTAM lowered SAPPHYRE bases mapping to another dataset’s genome from 1.21% to 0.25%, compared with 2.40% in Read2Tree (and 10.2% in *Pleophylla*, predominantly from *Pteromalus*; Online Methods). After screening and refinement, SAPPHYRE held just 3.8% of total and 0.5% of gap-free informative sites across all flagged categories combined (Figure 4C, D; Supplementary Note 1). Upstream, Kraken 2 filtering removed 1.6% of stored reads, including heavy microbial load in a museum specimen (Supplementary Table S14).

Applying this common attribution filter across all nine workflows raised SAPPHYRE’s median informative-site ratio against the strongest comparator from 0.49 to 0.51 in full alignments and from 1.24 to 1.34 in gap-free alignments. SAPPHYRE ranked first in 25 of 27 gap-free and 44 of 54 overall comparisons (Supplementary Tables S1–S10). The audit flagged 24.3% of Read2Tree’s total informative sites (5.5% foreign, 1.8% misplaced and 17.0% discordant, the last retained in cleaned counts), more than sixfold the rate in SAPPHYRE (3.8%; Figure 4C, D).

Refinement relocated 114 misplaced contigs and reduced the proportion of informative sites flagged as misplaced from 1.02% after CONTAM to 0.77% (Figure 4C, D; Supplementary Table S11).

Allelic representation also affected informative-site counts: SAPPHYRE writes IUPAC ambiguity codes at two-allele heterozygous positions, whereas Read2Tree and five workflows in Dietz et al. (8) emit a single nucleotide. Projecting SAPPHYRE’s heterozygous ambiguity calls onto homologous positions in those five workflows removed 6.4 to 14.7% of their total and 8.3 to 17.1% of their gap-free informative sites and removed 1 to 10% and 2 to 18% in Read2Tree (Supplementary Note 3; Supplementary Table S13).

Across all six masking steps (Figure 4C, D), Read2Tree lost 52.9% of its gap-free and 77.5% of its total informative sites, against 4.3% and 22.0% for SAPPHYRE and 0.8 to 22.0% and 3.1 to 42.7% for the pipelines of Dietz et al. (8).

### Recovered loci retain species-level phylogenetic signal

We assessed phylogenetic utility by comparing species trees inferred from matched numbers of loci. For each of the nine datasets, we sampled 25, 50, 100, 200 and 400 gene trees 20 times, inferred ASTRAL species trees and counted the previously delimited morphospecies recovered as clades with local posterior probability of at least 0.95 (Figure 6).

**Figure 6.**
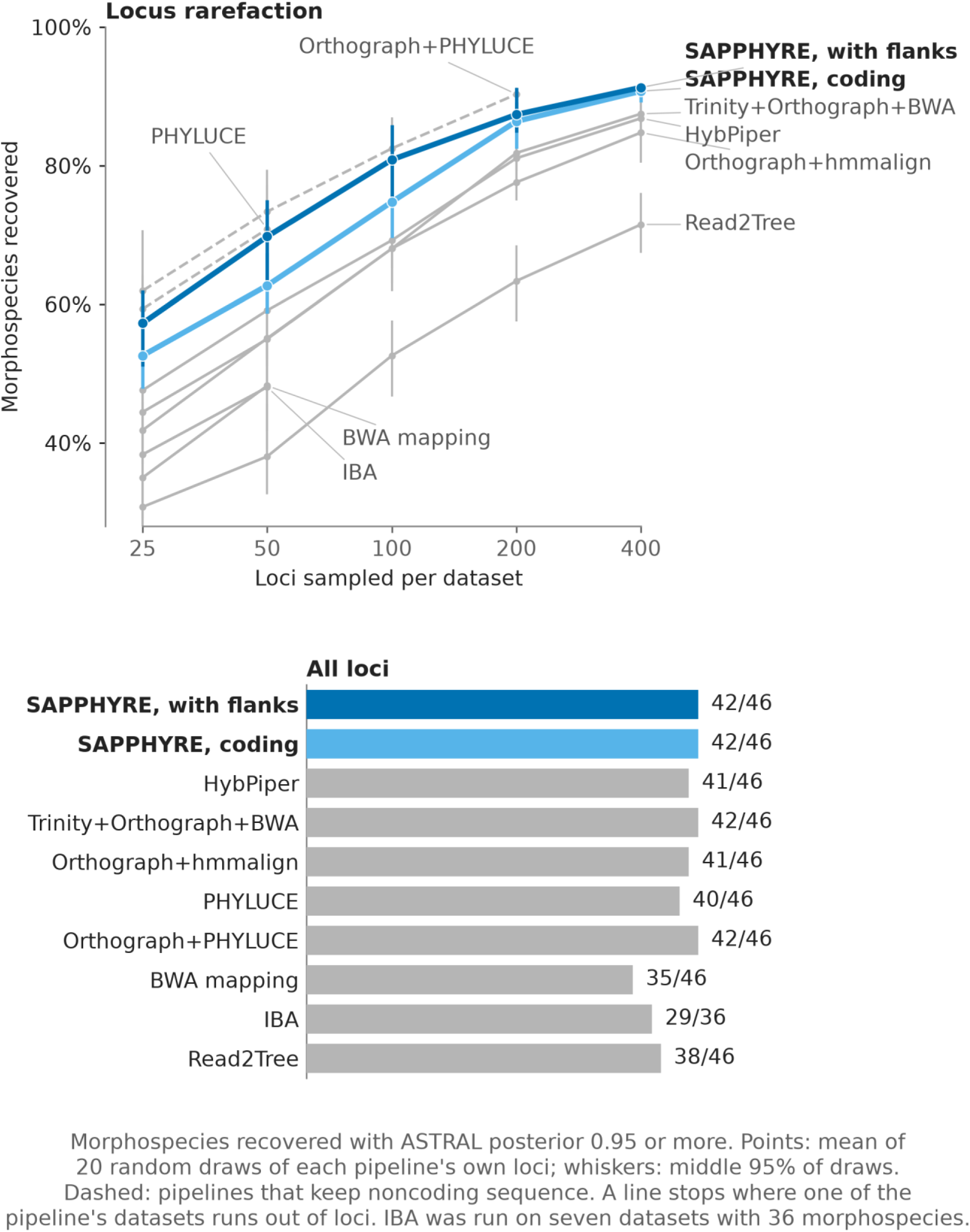
Species-level support at matched numbers of recovered loci. Top, the share of the 46 morphospecies of Dietz et al. (8) with two or more individuals whose individuals formed a clade with ASTRAL local posterior probability of 0.95 or more, summed over nine datasets, for species trees inferred from 25, 50, 100, 200 and 400 gene trees drawn at random from each pipeline’s own loci per dataset, as the mean of 20 replicates, with whiskers over the middle 95% of replicates. SAPPHYRE with the optional flanks mode is dark blue, SAPPHYRE coding sequence light blue and the eight comparator pipelines gray, each named at the end of its line; PHYLUCE and Orthograph+PHYLUCE, which keep noncoding sequence, are dashed. A line stops at the largest sample size that every dataset of the pipeline reaches. Bottom, morphospecies strongly recovered with all loci. IBA was run on seven datasets holding 36 morphospecies.

At 200 loci per dataset, SAPPHYRE recovered a mean 39.8 of the 46 eligible morphospecies, compared with 35.7 to 37.6 for the other coding-only workflows of Dietz et al. (8) and 29.2 for Read2Tree (per dataset in Supplementary Table S17). With all loci, however, SAPPHYRE, Orthograph+PHYLUCE and Trinity+Orthograph+BWA each recovered 42 morphospecies, and several other workflows were close; Read2Tree recovered 38. IBA, evaluated on seven datasets, recovered 29 of the 36 eligible morphospecies.

At 25 loci, PHYLUCE and Orthograph+PHYLUCE recovered means of 27.3 and 28.5 morphospecies, compared with 24.2 for SAPPHYRE’s coding-only output. Adding SAPPHYRE’s noncoding flanks raised that mean to 26.4, and to 40.2 at 200 loci, compared with 41.6 for Orthograph+PHYLUCE (Figure 6).

### Coding loci also anchor recovery of noncoding variation

Once coding fragments identify the locus and establish a shared coordinate system, the original reads can also supply adjacent noncoding sequence. SAPPHYRE’s optional flanks mode extends reconstructed rows into introns and flanking regions using the same libraries (Online Methods). Relative to coding-only output, it increased gap-free alignment length by 1.02- to 1.69-fold and total informative sites by 1.1- to 8.2-fold, giving the highest recovery values in 50 of 54 comparisons, all 27 gap-free comparisons among them, and more total informative sites than the two workflows retaining noncoding sequence in every dataset in which each comparator was run. Read2Tree had more raw total informative sites in *Pleophylla*, *Sphaerophoria*, *Taygetis* and *Stygopholcus* (Extended Data Figure 1; Supplementary Table S12).

Mapped to same-genus genomes in four datasets, shared regions of flanks-mode and PHYLUCE sequence showed similar rates of conflicting genomic positions (0.03 to 0.17% and 0.02 to 0.16% of aligned base pairs, respectively); 0.03 to 0.82% of flanks-mode sequence mapped outside its own locus (Supplementary Note 2).

## Discussion

Placing translated short reads directly onto reference protein coordinates decouples phylogenomic locus recovery from de novo contig assembly. Across nine metazoan genera, local reconstruction in amino-acid space consistently expanded gap-free alignment length and matrix occupancy without additional sequencing. These results suggest that phylogenomic utility need not depend on the reconstruction of complete genes in every specimen. Instead, discontinuous sequence fragments can contribute useful evolutionary information when their homologous positions are identified and aligned reliably across individuals.

Progressive subsampling of *Pleophylla* genomes demonstrates how much targeted coding signal survives in shallow skims. At 0.31× coverage, SAPPHYRE still recovered a median 541 of 954 target loci, and once paralog-prone loci were excluded, no degraded specimen was placed outside its species across any tested depth or read length, although the sparsest treatments left some placements unresolved. Shortening reads to 50 bp penalized recovery more heavily than subsampling: 50-bp reads at 3.3× yielded fewer coding bases than intact reads at 1.6×.

Pushing sensitivity down to low-depth fragments magnifies two distinct error sources requiring separate mitigation: cross-library carryover and paralogy. Unscreened cross-dataset carryover inflated raw informative-site counts before CONTAM removed nearly all detected foreign sequence at minimal cost to clean sites. Because CONTAM identifies carryover by comparing sequences across co-processed groups, it requires the contaminating donor group to be present in the run and detects no cross-dataset carryover when a single dataset is analyzed alone; reads from non-target organisms are removed separately with Kraken 2. For a single dataset, Kraken 2 can be run against a database that includes genomes of the outgroups and of an ingroup taxon, so that reads assigned outside the ingroup are removed. Paralog interference acted independently: 45 loci carrying a second, divergent copy elevated mismatch rates and perturbed shallow-skim placements in *Pleophylla* until excluded using full-depth genome libraries. At 1.6× coverage or below, the same screen detected none of the 45 flagged loci. This underscores the importance of full-depth genome libraries for this filtering step. These results suggest that, as recovery sensitivity increases, the principal limitation in sparse datasets may shift from detecting homologous sequence to correctly attributing it to the target specimen and identifying its orthologous origin. Greater sequence recovery may therefore yield diminishing improvements in phylogenetic inference unless accompanied by effective contamination screening and paralog discrimination.

Species-tree resolution scaled with both locus sample size and sequence class. At matched counts of 200 loci, SAPPHYRE’s coding alignments supported more delimited morphospecies than any other coding-only workflow, whereas several pipelines converged at 42 of 46 morphospecies when all available loci were used. Workflows retaining noncoding regions held an advantage at 25 loci. In the shared-locus comparison, introns and flanks held roughly 3.5 to 3.6 and 2.5 to 2.6 times as many informative columns per base as coding exons (Supplementary Note 2). SAPPHYRE’s anchored flanks mode partly closed this gap (Figure 6). These findings support a complementary strategy in which conserved protein-coding regions establish homology across divergent taxa, while adjacent, more variable noncoding regions provide additional resolution among closely related lineages. Recovering both sequence classes from the same fragmented libraries could therefore extend the phylogenetic utility of existing sequencing data across different evolutionary depths.

Although Read2Tree and SAPPHYRE both reconstruct predefined orthologs directly from reads without whole-dataset assembly, they differ in how they build and represent sequence. Read2Tree’s published analyses drew references from the OMA database (7), whose broad sampling can provide close nucleotide references. Both tools benefit from broader or closer taxonomic sampling up to saturation. With the identical 65-taxon panel, SAPPHYRE recovered more than 900 loci in every dataset and Read2Tree 565 to 969. Expanding SAPPHYRE’s panel sevenfold to the 448-taxon BUSCO metazoa_odb10 set altered recovery on the 582 shared loci by at most 5% (Supplementary Note 1). Read2Tree’s higher raw informative-site counts rested heavily on uncorroborated short segments. Its consensus can also rest on a single read and writes one allele at heterozygous sites (Figure 4; Supplementary Note 3). Corroborated target recovery provides a more reliable benchmark than raw informative-site volume. Moreover, Read2Tree maps each library sequentially to every reference taxon so that runtime grows proportionally with panel size, whereas SAPPHYRE screens all references in one DIAMOND pass and aligns reads to at most five top-ranked taxa per locus. Across the 210 libraries, SAPPHYRE ran approximately 22 times faster than Read2Tree under the matched-reference benchmark configuration, excluding SAPPHYRE’s optional Kraken 2 screening and subsequent CONTAM and refinement.

Several practical boundaries apply to protein-guided reconstruction. SAPPHYRE requires an appropriate reference protein panel and local read overlap, and does not perform de novo gene discovery, full genomic exon-architecture annotation or transcript-isoform phasing.

By reconstructing coding loci directly in protein alignment coordinates, SAPPHYRE increases matrix completeness and preserves species-level signal in sparse and fragmented libraries once carryover and paralogy are accounted for. Existing short-read collections and shallow genome skims can supply more phylogenomic data than their gene-assembly completeness suggests. This could be particularly valuable for archived sequencing collections and shallow genome skims.

## Online Methods

### Datasets and comparator pipelines

The benchmark used the paired Illumina datasets and 978-locus metazoan orthoset described by Dietz et al. (8), comprising 210 libraries in nine dataset groups: *Pleophylla*, *Lithobius*, *Chrysis*, *Sphaerophoria*, *Taygetis*, *Stygopholcus*, *Pteromalus*, *Rana* and *Discoglossus*. The seven comparator pipelines are those run by Dietz et al. (8), with their read processing, software versions and settings, and their values were taken or recomputed from that study as described under Recovery metrics. Runs used SAPPHYRE v0.12.0 with sapphyre_tools v0.13.27. Alignments used pyfamsa v0.7.0 rebuilt with a correction to FAMSA’s refinement scoring (refresh-bio/FAMSA pull request 67, commit d6cb4c1), which makes refined alignments reproducible.

### Input processing and homology detection

Reads were trimmed with an adaptation of the fastp algorithms (10), removing adapter sequence, detected per mate and from the overlap of paired reads, and poly-G tails, and reads with more than 40% of bases below quality 15 or more than five N bases were removed. Duplicate reads, including reverse complements, were collapsed, with occurrence counts kept as weights. Unique reads were split at N, fragments shorter than 90 bp were discarded, and a tandem-repeat filter removed periodic sequence. DIAMOND blastx in more-sensitive mode (--masking 0, --top 20, --min-orf 30, e-value 1e-4) screened reads against the reference protein database (12). Reference taxa were ranked by the number of reads among their strongest hits, pooled across loci, and for each locus the sequences of up to five top-ranked taxa holding that locus were selected (--top-ref-max 5; all of the locus’s references when fewer than five sequences were selected). For each read, targets scoring at least 90% of the best were kept. A hit overlapping a stronger hit by at least 30% was removed when both hit the same locus, or when they hit different loci and the stronger hit scored at least 1.1 times higher.

Before the DIAMOND search, the unique reads left after trimming, deduplication and filtering were screened with Kraken 2 v2.18.0-RC2 (11) against the PlusPF database of 2026-10-22 at a confidence of 0.1, and removing a unique read removed its duplicates. Reads assigned to Bacteria, Archaea, viruses, fungi or human were removed; reads classified as human were retained for *Rana* and *Discoglossus*, because the database holds no other vertebrate. Read counts, duplicates and removed reads for each library are in Supplementary Table S14.

BATH (13), which extends HMMER (14) to translated search, confirmed candidates using profiles built from FAMSA alignments of the selected references of each locus (15). The parts of each read matched by DIAMOND were searched as nucleotide sequence against the profiles of the loci they matched, and BATH handled strand, frame and frameshifts. Where a read’s hits to two loci overlapped by at least 30%, those to the weaker locus were removed, or all of them when the scores were within 5%. Confirmed hits were translated and placed in the reference alignment with bathalign, candidate ends extending into columns sparsely held by the references were trimmed, and nucleotide sequences were mapped codon by codon onto the amino-acid alignment.

### Candidate curation and sequence reconstruction

The aligned candidates were curated in three stages. FlexCull trimmed each candidate’s ends back to six consecutive residues found in the reference column, allowing two mismatches, trimmed around internal stop codons, and removed candidates shorter than 15 amino acids. BLOSUM62 outlier filtering grouped candidates by their start and end alignment columns and compared each candidate’s median BLOSUM62 distance to the references with the references’ distances to each other in the same window. The bound was calibrated per library, as a Theil–Sen fit of candidate distance on reference distance across all windows plus three robust standard deviations of the residuals, and candidates above it were removed. Ambiguity resolution (reads_resolve) built contigs from overlapping reads in regions where a library’s reads disagreed, scored them by per-column agreement with the reference sequences, kept the best, absorbed contigs sharing at least 95% identity with it and removed reads differing from it by more than 2%, for up to six passes. Within this stage, candidates differing from the duplicate-weighted consensus of the library’s candidates by a normalized Hamming distance of 0.075 or more were removed, first on amino acids and then on nucleotides. Each library’s reads were then combined into consensus rows, with IUPAC codes where no base reached 75% of duplicate-weighted reads.

Cross-taxon reconstruction combined per-locus files, realigned them, and merged each library’s overlapping sequences into one row per locus; at codon columns covered by at least four duplicate-weighted reads, a residue held by at least 75% of them set the codon. Where two fragments disagreed, the handoff between them was placed where their residues together were most frequent among the reference sequences. A codon left holding a masked N was filled from another overlapping codon that matched its other bases and coded the same residue. Recovery metrics and trees used these merged nucleotide alignments.

### Recovery metrics and summary calculations

Gaps, X, ? and N were treated as missing data, following Dietz et al. (8). Alignment length counted columns held by at least three individuals, and gap-free alignment length counted columns held by every individual in the dataset. Parsimony-informative columns held at least two nucleotides each occurring at least twice. Two-allele IUPAC codes counted toward column coverage but not as a nucleotide state in the parsimony-informative test. A locus counted as recovered when at least one column survived the filter, with no minimum length. SAPPHYRE values were calculated from the merged nucleotide alignments. Comparator length and informative-site values were recomputed from the alignments in the supplement of Dietz et al. (8) under the same definitions, using their alignments with outlier sequences removed for BWA mapping, Trinity+Orthograph+BWA, Orthograph+hmmalign and HybPiper and their raw alignments for IBA, PHYLUCE and Orthograph+PHYLUCE. Their Table S5 reports total alignment length after removing positions held by fewer than three individuals for the first four pipelines but before that filter for the last three, and its locus counts for IBA and Orthograph+PHYLUCE include loci held by fewer than three individuals. We apply the filter to all seven and recount loci under it. Their reported gap-free parsimony-informative sites for *Pteromalus* PHYLUCE (5,227) could not be reproduced from the supplementary alignments (8,823), nor their gap-free locus count for BWA mapping in *Pleophylla* (215, against 217 recounted). All other values match Table S5, and the corrected cells are marked in Supplementary Tables S1–S9. For each dataset and metric, the comparator baseline was the largest available value among the eight alternatives, the seven of Dietz et al. (8) and Read2Tree. Entries reported as unavailable were omitted for that comparison. A fold ratio was SAPPHYRE’s value divided by this baseline. Medians were calculated across the nine dataset-level ratios, and rankings were calculated across all 54 comparisons and across the 27 gap-free comparisons.

### Degradation analysis

The degradation analysis used the eight *Pleophylla* low-coverage genomes (9), SRR28410979 to SRR28410986. The two *Omaloplia* genomes, SRR28410977 and SRR28410978, and every other sample stayed at full data. Seqtk sample kept 50%, 20%, 10% or 4% of read pairs with seed 100. Seqtk trimfq -L trimmed both mates of every pair to their first 100, 75, 60 or 50 bases, keeping shorter reads unchanged and merging no pairs, following Chhangawala et al. (16). The 75- and 50-bp read lengths were also applied to the 20%, 10% and 4% subsets. Below 90 bp, the read-length floors, including the 90 bp fragment minimum, the minimum ORFs of DIAMOND and BATH and the minimum hit and candidate lengths, were scaled by L/90. Degradation sets used the 954-locus metazoan panel of OrthoDB v10 (BUSCO metazoa_odb10). Each level was run on this panel with the benchmark datasets and 48 further *Pleophylla* libraries, through reconcile alone and through CONTAM + refine, each with all loci and without loci that held a second, divergent copy in at least two of the ten full-depth genome libraries (Supplementary Methods). SAPPHYRE results for the degraded specimens are those with CONTAM + refine and without these loci; the other three treatments show the effect of each step. Bases per specimen counted the non-missing positions of each degraded specimen in the concatenated matrix with all loci, and loci per specimen the loci where it held at least one. Coverage was the total read bases of both mates divided by the genome size of 1.3 Gb estimated by Dietz et al. (9). Mismatches of the genome rows to the capture consensus were counted against target-enrichment samples of the same species complex (Supplementary Methods).

### Screening and configuration analyses

Configuration analyses compared five treatments. Base retained at most five reference taxa and had no screen. MIN3 applied --min-count 3 at merge to the Base alignments, which drops a sequence before merging when fewer than three reads, duplicates included, support it. CONTAM screened the Base alignments for cross-dataset contamination, as described below. Combined applied CONTAM with --min-count 3 at merge. REF10 raised --top-ref-max to 10 on the same orthoset and applied CONTAM. SAPPHYRE in the main text is CONTAM + refine.

CONTAM ran crosscontam after reconcile across all 210 libraries, with libraries grouped by dataset. As in CroCo (17), which screens assembled transcriptomes by pairwise BLASTN and expression level, sequences were compared across all samples and abundance informed the decision. All-against-all comparison is also used to find contamination in public databases (18). Within each locus, all-against-all blastn with an 85% identity floor identified sequences matching another group at 99% identity or higher over at least half their length and over at least 100 bp or 70% of their length. Such a sequence was removed unless it matched at least 34% of the other libraries in its own group at 97% identity or higher, or its read depth reached half of its library’s median. A sequence was also removed if its hit to a library pair already classed as contaminated reached 97% identity over at least half its length, its depth was below its library’s median, and that hit exceeded its best own-group hit by at least one percentage point. A pair was classed as contaminated when it shared at least 15 loci, under half of the smaller library’s loci, at a median identity of at least 97%, with at least one locus at 99% or higher. Before merge, a further pass compared 27-mers across groups at each locus. A block of at least 40 bases, built from 27-mers held by at least two libraries of another group, at a higher share than in its own group and by under 34% of its own group, and matching its own columns below 90%, was treated as foreign. Its sequence was removed whole if the block covered at least half of it or the remainder matched its columns below 85%. Otherwise the block’s codons were gapped.

Read2Tree’s current release, v2.0.1, maps short reads with minimap2 (19) in short-read mode (-ax sr), whereas its published benchmarks used v0.1.5 with NextGenMap (20), which accepts alignments down to 65% identity. On 200,000 read pairs of one *Taygetis* library mapped to the *Danaus* reference, minimap2 mapped 750 reads against 16,983 for NextGenMap. It recovered 49% of NextGenMap’s reads at 90–95% identity, 10% at 85–90% and under 2% below 85%. Across all 210 benchmark libraries, Read2Tree v2.0.1 approached SAPPHYRE’s locus recovery only in *Pteromalus* (952 loci against 971), which has a close reference relative in *Nasonia*. It recovered 13 to 84 loci (60 to 631 informative sites, against 12,919 to 74,975 for SAPPHYRE) in the seven datasets other than *Pteromalus* and *Pleophylla*. In *Pleophylla*, 92% of bases recovered across 556 loci were cross-contaminating *Pteromalus* reads mapped to *Nasonia*, and in *Lithobius* only 4.7% of recovered bases mapped via its myriapod relative *Strigamia* (Supplementary Note 3). Because v0.1.5 with NextGenMap recovered substantially more homologous sequence across divergent taxa and matches the published Read2Tree benchmarks, we ran Read2Tree v0.1.5 (7) with NextGenMap 0.5.5 (20) and samtools 1.25 (21) at its default settings (NextGenMap minimum identity 0.65, sequence selection by completeness, minimum coverage of one read per consensus base). It received the deposited reads without Kraken 2 screening. The Kraken 2 screen changed SAPPHYRE’s median recovery ratios to the best comparator by at most 0.03 and changed no rank. Without it, reads classified as bacterial, fungal, viral or human made up 0.15% of the reads in SAPPHYRE’s per-library alignments (median 0.12% per library, at most 2.4%). In the seven arthropod datasets, they were the majority of a locus’s reads in 77 of 142,975 library–locus combinations. Read2Tree’s references were the coding sequences of the 65-taxon reference proteins, taken from the source annotations (NCBI RefSeq and GenBank, Ensembl release 85, Ensembl Metazoa releases 32 and 57, and i5k gene sets) when a coding sequence translated to the reference protein exactly or at 90% identity or higher over at least half its length, and, for 17 taxa with incomplete annotations, from miniprot 0.18 (22) alignments of the reference protein to the genome of the same species where these agreed better. Where no exact match existed, Read2Tree’s reference protein was the translation of the matched sequence. This covered 99.2% of the 70,802 reference proteins, 93.0% with an exact translation. Read2Tree accepts one sequence per species and locus, so taxa with several copies kept the copy with the highest hmmsearch (14) bit score against the locus HMM. Read2Tree mapped every library to the coding sequences of all 65 taxa and, for each locus, kept the consensus built on one reference taxon, selected by completeness. Each library was mapped with four threads. Recovery was measured on the merged alignments, with reference rows removed, using the definitions under Recovery metrics.

Each alignment row was split into aligned segments at gaps (- and .) and at N, X and ?; IUPAC heterozygous codes remained within segments. For Figure 4, segments shorter than a minimum length were masked and informative sites recounted on alignments from which the attribution test had removed foreign and misplaced sequence; retention is the pooled count after masking divided by the pooled count before, and gap-free counts used the columns held by every individual before masking. Segments of 100 bp or more were externally supported when they matched their own gene profile in BATH (13) with at least 20 bits within 20 profile positions of the position implied by their alignment columns and, for five datasets, when minimap2 (19) placed them within 2 kb of the locus located by miniprot (22) in a genome of the same genus (*Chrysis angustula* GCA_965642015.1, *Sphaerophoria taeniata* GCA_943590905.1, *Pteromalus puparum* GCA_012977825.3, *Rana temporaria* GCA_905171775.1 and *Discoglossus pictus* GCA_027410445.1). Segments of 12 to 99 bp were corroborated when the same specimen’s externally supported sequence from another pipeline contained the segment with no mismatch (under 40 bp) or one mismatch (40 to 99 bp), and were masked base by base where the corroborating base differed.

The refine pass (toolset refine) ran after CONTAM. Within each locus, every contig was realigned at the amino-acid level, with free end gaps, to a profile of the other samples’ contigs in the existing alignment columns. Columns held by the same sample’s other contigs were closed to it. A move was kept only when the contig had at least 10 residues in columns held by other samples, kept at least 0.8 times as many after the move, and gained at least 3 matches and 0.2 in match rate against the other samples’ majority residue. Nucleotides followed codon by codon, and merge then reran.

Flanks mode (toolset flanks, --occupancy 0.65 --agree 0.7) ran on the refined alignments. For each merged row it took the reads behind the row, extended the row’s ends and the gaps between its exons over all reads of the library, and stopped a row-end extension where fewer than 70% of the reads agreed or read depth jumped into a repeat; inside introns, growth followed the reads carrying the majority base. Intron columns held by fewer than 65% of a locus’s individuals were removed, and flanks were cut back from their outer end to the first column held by 65% of individuals. Flanks and whole introns were aligned per block with FAMSA and placed between the coding columns they join, and intron pieces reaching from one side only were placed onto their block. Blocks were screened for foreign sequence with the CONTAM k-mer rule when the run held more than one dataset, and intron blocks were trimmed where they matched the other rows below 80% identity (90% in blocks with no whole intron) over 20-column windows. Flanks-mode values appear only in Figures 2 and 6, Extended Data Figure 1, Supplementary Figures S3–S5, Supplementary Note 2 and Supplementary Table S12.

### Contamination and misalignment attribution

Foreign and misplaced sequence were identified with one row-level test applied to SAPPHYRE, all seven comparators and Read2Tree. Foreign blocks were runs of at least 40 bases built from 27-mers held by at least two individuals of another dataset and by under 34% of individuals in their own dataset, at a lower share than in the donor dataset, that also matched the majority of the other rows in their columns below 90%. In the remaining sequence, a 30-nucleotide window with at least 15 columns held by two or more other rows was flagged when under half of those columns matched the majority of the other rows. A flagged stretch was misplaced if it aligned at 75% identity or higher to the consensus of its own gene, near its position or at another seeded position. Flagged stretches that were not misplaced are termed discordant sequence. Foreign sequence was removed first, then misplaced sequence, and informative sites were recounted after each step, so a site counts under the first cause that removes it. Primary values in Figure 2, Extended Data Table 1 and Supplementary Tables S1–S10 are before removal. Cleaned informative-site values exclude both and appear in Supplementary Note 1 and beside the primary values in Supplementary Tables S1–S10. To assess CONTAM and Read2Tree independently of this rule, sequences of at least 60 nt, with Read2Tree rows split at N, were mapped with minimap2 2.31 (19) in short-read mode to the coding sequences of the 978 loci in the five same-genus genomes listed above, located with miniprot 0.18 (22) from the reference proteins. Each was assigned to the genome of its best alignment when at least 60 bases aligned at 90% identity or higher. For heterozygous sites, each two-base ambiguity code in SAPPHYRE’s rows was located in the same individual’s row of each comparator by the 10 bases on either side, searched on both strands; contexts found more than once in an individual were dropped. In the five comparators of Dietz et al. (8) that write single bases (Orthograph+hmmalign, IBA, HybPiper, PHYLUCE and Orthograph+PHYLUCE) and in Read2Tree, the code was written in place of their base and informative sites were recounted in their published columns.

### Matrix fill

For Figure 3, an individual’s bases at a locus were counted in columns held by at least three individuals, divided by three times the locus’s BUSCO profile HMM length, and capped at 1. Fill was the mean across all 978 loci and all individuals of a dataset, with unrecovered loci counted as zero. Comparators used the alignments of Dietz et al. (8) restricted to positions held by at least three individuals, with outlier sequences removed for the four pipelines where Dietz et al. applied outlier removal. Read2Tree used its merged alignments with reference rows removed. Where a comparator named loci by reference exon, exons were assigned to loci by DIAMOND blastx against the BUSCO proteins.

### Phylogenetic inference

Trees were inferred on all nine datasets for seven configurations, Base, MIN3, CONTAM, Combined, REF10, CONTAM + refine, and flanks mode, from full and gap-free matrices, giving 126 runs. Each run used IQ-TREE 3.1.4 (23) with GTR+I+G and seed 1 to infer one tree per locus and a concatenated tree with 1,000 ultrafast bootstrap replicates (24), calculated gene and site concordance factors (25,26), and inferred a species tree with ASTRAL 5.7.8 (27). For the degradation sets, a concatenated tree was also inferred without the degraded specimens. Locus rarefaction used gene trees inferred with these settings for every pipeline, from the alignments of Dietz et al. (8), SAPPHYRE and Read2Tree. For each pipeline and dataset, ASTRAL 5.7.8 inferred species trees from 25, 50, 100, 200 and 400 gene trees drawn without replacement, 20 seeded replicates each, and from all gene trees. A morphospecies with two or more individuals counted as recovered when its individuals formed a clade, and as strongly recovered when that clade had local posterior probability (28) of 0.95 or more. For the degradation sets, as in Dietz et al. (9), the concatenated matrix was partitioned by gene, with partitions merged and models selected by ModelFinder (29,30), and branch support came from SH-aLRT tests (31) and 1,000 ultrafast bootstrap replicates; their gene trees also used ModelFinder models. Degradation trees were inferred for each of the four treatments from matrices of columns held by at least three individuals and of columns held by at least 50% of individuals (Supplementary Methods), and placements in the main text are from the 50% matrices. Each degraded specimen was scored with the other degraded specimens pruned, against its species as delimited by Dietz et al. (9), with the two lineages of *P. fasciatipennis* as separate species. It counted as within its species when its sister clade held only samples of that species. Otherwise, branches with SH-aLRT below 80 or ultrafast bootstrap below 95 were collapsed, and the specimen counted as unresolved when some resolution of the collapsed tree placed it within its species and as misplaced when none did. Each species took the worse outcome of its two specimens.

### Software and reproducibility

SAPPHYRE is implemented in Python with computationally intensive operations in the sapphyre_tools Rust library. Runs used DIAMOND (12), BATH (13) and FAMSA through pyfamsa (15) on an AMD Ryzen 9 9950X workstation with 192 GB RAM and 16 threads. Versions were DIAMOND v2.2.9 (kmmoran branch of github.com/bbuchfink/diamond, commit 75be758b), BATH (main branch, commit a18fc8a6) and Seqtk v1.4. Preparation of the 210 libraries took 387 s of wall time with 16 threads, and the optional Kraken 2 screen added 2,501 s, using Kraken 2 v2.18.0-RC2 with chunked database loading (DerrickWood/kraken2 pull request 1073). From DIAMOND through reconcile, the Base configuration took 9,127 s of wall time. Source code is available at https://github.com/kevinmoran1988/SAPPHYRE.

### Use of large language models

Claude (Anthropic), through Claude Code, was used under the authors’ direction to write and revise parts of the SAPPHYRE and sapphyre_tools code and tests, to write analysis and figure scripts, to run analyses specified by the authors, and to draft and revise manuscript text; Gemini (Google) and ChatGPT (OpenAI) were used to review and edit manuscript text. The authors designed the software and analyses, reviewed all code, results and text, and take full responsibility for them.

## Data availability

The 978-locus reference panel and benchmark datasets are described by Dietz et al. (8), and read accessions are in their Supplementary Table 1. Degradation reads are SRR28410977 to SRR28410986 (9), and the degradation analysis used BUSCO metazoa_odb10 (OrthoDB v10.1). The 48 further *Pleophylla* libraries are target-enrichment libraries SRR27541688 to SRR27541735 (9). Detailed comparison and configuration values are provided in Supplementary Tables S1–S17. Final alignments, trees, analysis scripts with the commands used and supporting data are archived on Zenodo (https://doi.org/10.5281/zenodo.24604950).

## Code availability

SAPPHYRE is available at https://github.com/kevinmoran1988/SAPPHYRE and from PyPI (sapphyre), with sapphyre_tools from PyPI (sapphyre-tools). Version 0.12.0 is archived on Zenodo (https://doi.org/10.5281/zenodo.24603272).

## Author contributions

K.M.M. conceived the study, designed SAPPHYRE and directed its development, developed SAPPHYRE and sapphyre_tools, designed and performed the analyses, and wrote the manuscript. A.J.P. and M.D.V. developed SAPPHYRE and sapphyre_tools under the direction of K.M.M., with M.D.V. leading the initial sapphyre_tools library. J.H.S. and D.D.M. supervised the project and acquired funding, and D.D.M. reviewed and edited the manuscript. C.M. contributed to the study design and the reference panel. All authors reviewed and approved the final manuscript.

## Acknowledgements

We thank Chubak Bidpaa and GitHub user bicobus for early contributions to the SAPPHYRE code. We thank Benjamin Buchfink, who maintains DIAMOND, and Genevieve Krause and Travis Wheeler, who maintain BATH. We thank Spandana Bharadwaj and Mathew Price for testing early versions of SAPPHYRE.

## Extended Data legends

**Extended Data Figure 1.**
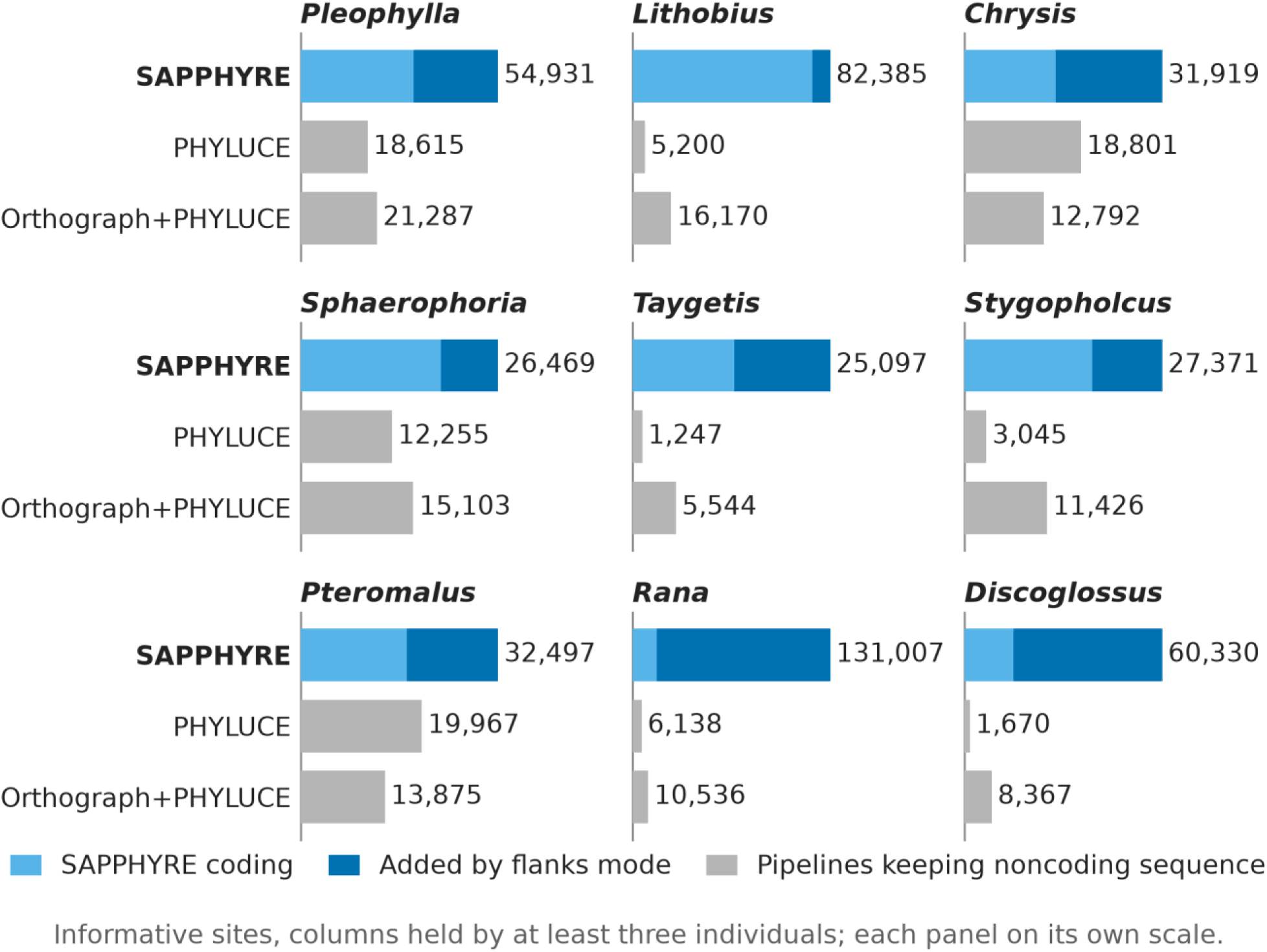
Additional phylogenetic variation from noncoding flanks and introns. Bars give total informative sites per dataset, in columns held by at least three individuals, for SAPPHYRE coding sequence with the sites flanks mode adds, beside the two comparators that keep noncoding sequence, PHYLUCE and Orthograph+PHYLUCE, from the alignments of Dietz et al. (8), recounted as described in Online Methods. Each panel has its own scale.

**Extended Data Table 1.** SAPPHYRE recovery by dataset. Ratios to the best of eight comparators, the seven of Dietz et al. (8) and Read2Tree, are in parentheses. Values precede removal of foreign and misplaced sequence.

| **Dataset** | **Gap-free loci** | **Gap-free length (bp)** | **Gap-free informative sites** | **Loci** | **Alignment length (bp)** | **Informative sites** |
|---|---|---|---|---|---|---|
| *Pleophylla* | 637 (1.09) | 287,908 (1.59) | 11,297 (1.46) | 977 (1.05) | 864,648 (1.46) | 31,450 (0.34) |
| *Lithobius* | 327 (2.21) | 76,701 (2.81) | 18,847 (2.72) | 950 (1.33) | 469,516 (1.90) | 74,975 (1.65) |
| *Chrysis* | 921 (1.06) | 600,514 (1.40) | 8,036 (0.80) | 977 (1.01) | 1,054,450 (1.33) | 14,758 (0.49) |
| *Sphaerophoria* | 715 (1.14) | 279,956 (1.54) | 6,343 (1.29) | 971 (1.03) | 893,775 (1.95) | 18,784 (0.67) |
| *Taygetis* | 770 (1.18) | 278,187 (1.64) | 4,495 (0.95) | 976 (1.15) | 781,925 (1.78) | 12,919 (0.38) |
| *Stygopholcus* | 448 (1.24) | 88,804 (1.31) | 4,292 (1.36) | 949 (1.23) | 526,512 (2.27) | 17,684 (0.50) |
| *Pteromalus* | 922 (1.03) | 619,372 (1.04) | 9,532 (0.62) | 971 (1.00) | 1,073,177 (1.01) | 17,526 (0.56) |
| *Rana* | 738 (1.11) | 499,808 (1.76) | 10,337 (1.07) | 910 (1.19) | 731,638 (1.41) | 16,070 (0.47) |
| *Discoglossus* | 548 (1.37) | 209,957 (2.15) | 5,313 (1.24) | 944 (1.13) | 666,784 (1.50) | 14,910 (0.47) |
| Median ratio | 1.14 | 1.59 | 1.24 | 1.13 | 1.50 | 0.49 |

Ratios below 1 indicate a higher value for an existing comparator in that dataset and metric.

