## Supplemental Data 1 for "SAPPHYRE: Protein-guided recovery of phylogenomic loci from fragmented and low-coverage sequencing data"

### Supplementary Note 1. Screens, configurations and the source of foreign sequence

We compared the cross-dataset screen with a read-depth filter and with no screen, before the refine pass (Supplementary Table S10). Clean informative sites are those left after foreign and misplaced sequence are removed. CONTAM removed 9,870 sequences and cut 441 foreign blocks from otherwise native sequences across 171 of the 210 libraries. In *Pleophylla*, total informative sites fell from 81,159 to 31,658, lowering the ratio to the best of the seven comparators of Dietz et al. (8) from 3.28 to 1.28, while gap-free informative sites changed from 11,418 to 11,312. Across all nine datasets, CONTAM reduced gap-free alignment length by at most 2.5%.

Requiring three supporting reads per sequence (MIN3) lowered the foreign share to 4.6%, but kept 67% of clean total informative sites and 94% of clean gap-free informative sites. Recovered loci fell from 8,635 to 7,712 across the nine datasets, and SAPPHYRE ranked first in 36 of 54 comparisons.

Detecting foreign sequence by comparison requires the donor in the run. In random subsets of the benchmark, the test found a mean of 19.7% of foreign bases with two datasets, 19.7% with three, 49.0% with five and 81.2% with seven. One dataset alone found none.

Raising the reference taxa selected per locus from five to ten raised unscreened total informative sites from 300,271 to 370,916, and 63.4% of the rise was foreign sequence. With CONTAM applied, ten taxa gave 229,037 sites compared with 219,711 for five.

A denser panel of related references had the opposite effect. Loci of the 65-taxon odb9 panel and of BUSCO metazoa_odb10 (448 taxa; Supplementary Methods) were paired when reference proteins of shared taxa were identical, which joined 582 loci. On these loci, the attribution test found 18,417 foreign informative sites in unscreened SAPPHYRE alignments with odb10 against 36,632 with odb9, a foreign share of 12.9% against 21.7%, while recovered bases, rows and alignment length differed by at most 5% per dataset and clean informative sites fell 5.8%. The 372 odb10 loci absent from odb9 recovered a median 13% of their reference length per specimen in the capture libraries, against 50% for shared loci, but at least as much as shared loci in the eight *Pleophylla* genome skims; they were not targets of the capture baits, so the comparison is restricted to shared loci.

The foreign sequence came from libraries of this benchmark. *Chrysis* and *Pteromalus* supplied 68.0% of foreign bases in SAPPHYRE’s unscreened alignments, and *Pleophylla* received 56.1%. Orthograph+hmmalign, which starts from its own assemblies, showed the same pattern: *Pteromalus*, *Sphaerophoria* and *Chrysis* supplied 80.3% of its foreign bases and *Pleophylla* received 41.4%. Foreign pieces were present in the deposited reads of the four libraries checked, at a median of 3 copies against a summed donor depth of 7,039. This makes pipeline processing an unlikely source in those libraries. Dataset pairs sharing a sequencing pool gave 83.0% of foreign bases, but sample-level pairing was close to chance (57.2% against 53.4%) and SRA headers carry no flow cell or lane, so the route remains unresolved.

Filtering changed total alignment length and total informative-site counts more than their gap-free counterparts. Combined reduced *Pleophylla* total alignment length from 910,692 to 585,668, while gap-free length changed from 290,509 to 279,800. MIN3 reduced gap-free length most in *Discoglossus*, to 0.81 of Base. These results localize most of the filtering sensitivity to columns that are removed by gap-free filtering.

REF10 changed total alignment length by at most 4.9% and gap-free length by at most 5.6% relative to CONTAM. Without a screen, 30.0% of REF10’s total informative sites were foreign.

The choice of screen depends on what is in the run. CONTAM removed the most foreign sequence at the lowest cost, and it needs the donor among the datasets. A read-depth filter removes foreign sequence only as a side effect of removing low-support sequence, and it cost the most loci and informative sites of the two. Because the foreign pieces are in the deposited reads, any pipeline that keeps low-count sequence can carry them into a matrix.

#### Supplementary Note 2. Flanks-mode quality

Flanks-mode sequence was mapped to genomes of the same genus for four datasets: *Chrysis angustula* (GCA_965642015.1), *Sphaerophoria taeniata* (GCA_943590905.1), *Rana temporaria* (GCF_905171775.1) and *Discoglossus pictus* (GCA_027410445.1). Each individual’s sequence was mapped with minimap2 2.31 in splice mode, keeping primary mappings with MAPQ of 30 or more and exon-like segments of at least 50 aligned bases at 80% identity, with five bases excluded at mapping ends, indels and splice junctions. On noncoding regions that flanks mode and PHYLUCE recovered for the same individuals, two aligned bases conflict when they map to different genomic positions, and bases that map to the same position should share a column. Flanks mode placed 0.027 to 0.168% of aligned base pairs at conflicting positions, against 0.024 to 0.158% for PHYLUCE, and kept 98.8 to 99.5% of same-position bases together, against 99.7 to 99.9%. Across each pipeline’s whole output, 0.03 to 0.82% of flanks-mode sequence mapped outside its own locus, against 0.05 to 9.3% for PHYLUCE, whose output also contains coding sequence.

| Dataset | Conflicting pairs, flanks mode | Conflicting pairs, PHYLUCE | Same-position pairs together, flanks mode | Same-position pairs together, PHYLUCE | Off-locus, flanks mode | Off-locus, PHYLUCE |
| --- | ---: | ---: | ---: | ---: | ---: | ---: |
| *Chrysis* | 0.027% | 0.024% | 99.4% | 99.9% | 0.03% | 0.05% |
| *Sphaerophoria* | 0.154% | 0.108% | 99.0% | 99.8% | 0.41% | 1.03% |
| *Discoglossus* | 0.039% | 0.028% | 99.5% | 99.9% | 0.27% | 4.00% |
| *Rana* | 0.168% | 0.158% | 98.8% | 99.7% | 0.82% | 9.26% |

On the loci and individuals that flanks mode shares with PHYLUCE and with Orthograph+PHYLUCE, columns were classed as coding, intron (noncoding between the first and last coding column) or flank (noncoding outside them). Per 1,000 bases, flanks-mode introns held 4.6 / 5.0 informative columns and flanks 3.4 / 3.5, against 1.3 / 1.4 in coding columns. Columns that keep every species together, the signal for relationships between species, numbered 1.7 / 1.7 per 1,000 bases in introns and 1.7 / 1.5 in flanks, against 0.7 / 0.7 in coding columns and 1.5 / 1.3 in PHYLUCE flanks. Values are medians over the nine datasets, for PHYLUCE’s loci and Orthograph+PHYLUCE’s loci.

| Columns | Informative per 1,000 bases, flanks mode | Informative per 1,000 bases, PHYLUCE | Species-level per 1,000 bases, flanks mode | Species-level per 1,000 bases, PHYLUCE |
| --- | ---: | ---: | ---: | ---: |
| Coding | 1.3 / 1.4 | 1.6 / 1.6 | 0.7 / 0.7 | 0.6 / 0.5 |
| Intron | 4.6 / 5.0 | 4.8 / 4.6 | 1.7 / 1.7 | 1.6 / 1.4 |
| Flank | 3.4 / 3.5 | 4.2 / 4.3 | 1.7 / 1.5 | 1.5 / 1.3 |

### Supplementary Methods. Degradation analysis

The reference protein sequences of BUSCO metazoa_odb10 (OrthoDB v10.1, created 2024-01-08; 954 loci, 364,527 sequences from 448 species) were built into a SAPPHYRE orthoset with makeref at default settings. The 210 benchmark libraries, the 48 further *Pleophylla* libraries, the two *Omaloplia* genomes and the degradation sets were processed on this orthoset from the Kraken 2-screened reads with the settings of the Online Methods. Besides the full-data set and the 14 degraded sets of Figure 5, two further replicate subsamples at each of 10% and 4% of read pairs used seeds 101 and 102. In the SAPPHYRE result, every specimen was placed within its species in all four replicates, including *P. nelshoogteensis*, which was unresolved at 4% with seed 100.

Each set was reconciled with the full *Pleophylla* data and the two *Omaloplia* genomes.

Paralog-prone loci were found from the ten full-depth genome libraries, eight of *Pleophylla* and two of *Omaloplia*. A locus was flagged in a library when, after overlapping contigs were absorbed, a second contig overlapped the chosen one by more than 15 nt, was not contained in it, and matched it below 98% amino-acid identity over their shared columns. Loci flagged in at least two of the ten libraries (45 of 954) were removed. As a control, three random sets of 45 of the other loci were removed instead from the full-depth matrix with CONTAM + refine.

Mismatches to the capture consensus measured noise in the genome rows of *P. nelshoogteensis* (SRR28410981, SRR28410982) and *P. fasciatipennis* (SRR28410983, SRR28410984) against 16 target-enrichment samples of the species complex: six of *P. nelshoogteensis*, six of *P. fasciatipennis* (both lineages) and four of *P. pseudopilosa*. A column was tested when the genome row held a base and at least four of the target-enrichment samples held bases that all agreed, and counted as a mismatch when the genome row held a different base. The rate is mismatches divided by tested columns. Three target-enrichment samples, tested the same way with themselves left out, gave the rate for capture data.

Concatenated matrices were built from columns held by at least three individuals and from columns with data in at least 50% of individuals, counted over the whole matrix. Each matrix was analyzed with IQ-TREE 3.1.4 (23) as in Dietz et al. (9): partitioned by gene, with partitions merged and models selected by ModelFinder (29,30), one search, and support from SH-aLRT tests (31) and 1,000 ultrafast bootstrap replicates (24). Gene trees with ModelFinder models were inferred once per set for each screening treatment, from the matrix of columns held by at least three individuals, and reused for the other matrices. ASTRAL 5.7.8 (27) inferred species trees from the gene trees of the loci in each three-individual matrix.

### Supplementary Note 3. Read2Tree mapper sensitivity, short segments and additional sequence

minimap2 (-ax sr), as called by Read2Tree 2.0.1, reproduced far fewer NextGenMap placements at moderate to low alignment identity: on 200,000 read pairs of a *Taygetis* library mapped to the *Danaus* reference, minimap2 mapped 750 reads against 16,983 for NextGenMap. It reproduced 0.5 to 1.8% of NextGenMap’s placements at 75 to 85% identity, 10.4% at 85 to 90% and 49.0% at 90 to 95%. Across all 210 capture libraries, Read2Tree 2.0.1 recovered 952 loci in *Pteromalus* (near reference *Nasonia*), 556 loci in *Pleophylla* (where 92% of bases were contaminating *Pteromalus* reads mapped to *Nasonia*), and 13 to 84 loci (60 to 631 informative sites) across the remaining seven datasets, with only 4.7% of *Lithobius* bases mapping to its relative *Strigamia*.

Of Read2Tree’s short-segment bases, 58.0% were corroborated by the same specimen in another pipeline, 3.1% by the same morphospecies and 1.7% by another specimen, 1.8% matched only unsupported sequence, 1.3% had ambiguous matches and 34.1% were unconfirmed; for SAPPHYRE the values were 28.0, 5.9, 3.5, 1.8, 0.8 and 60.0%, because its short segments often lie where no other pipeline has sequence. Windows cut from externally supported sequence were corroborated in 89 to 92% of cases and windows from unsupported sequence in 21 to 24%, so corroboration does not separate the two cleanly; shuffled segments were corroborated in 0.02% of cases at 12 to 19 bp and never at longer lengths. Requiring the scored base itself to be corroborated changed the losses little, and removing SAPPHYRE’s sequence from the corroborating set changed Read2Tree’s losses by about two percentage points (24 to 48% against 22 to 46% of gap-free informative sites).

In the five datasets with a genome of the same genus, segments of 200 bp or more from both pipelines were tested for a hit to their own gene profile and a placement at the expected genomic locus (Online Methods). The table below gives the results by sequence group. Writing SAPPHYRE’s ambiguity code at Read2Tree’s single-allele heterozygous sites removed 1 to 10% of its informative sites (2 to 18% gap-free), similar to the pipelines in Supplementary Table S13. Resolving SAPPHYRE’s codes to one random allele after the other masking steps would add 26.7% gap-free and 13.3% total informative sites.

| Sequence of 200 bp or more | SAPPHYRE (Mb) | SAPPHYRE fails both | SAPPHYRE passes both | Read2Tree (Mb) | Read2Tree fails both | Read2Tree passes both |
| --- | ---: | ---: | ---: | ---: | ---: | ---: |
| *Recovered by this pipeline only* | 8.95 | 0.4% | 85.3% | 0.12 | 95.2% | 0.0% |
| *Shared with the other pipeline* | 33.3 | 0.4% | 81.1% | 4.78 | 0.0% | 90.4% |
| *Extends past the other pipeline’s row* | – | – | – | 0.04 | 0.6% | 72.2% |
| *In the other pipeline only for another specimen* | 7.03 | 0.3% | 86.0% | 0.007 | 3.5% | 63.0% |

### Supplementary Figure S1

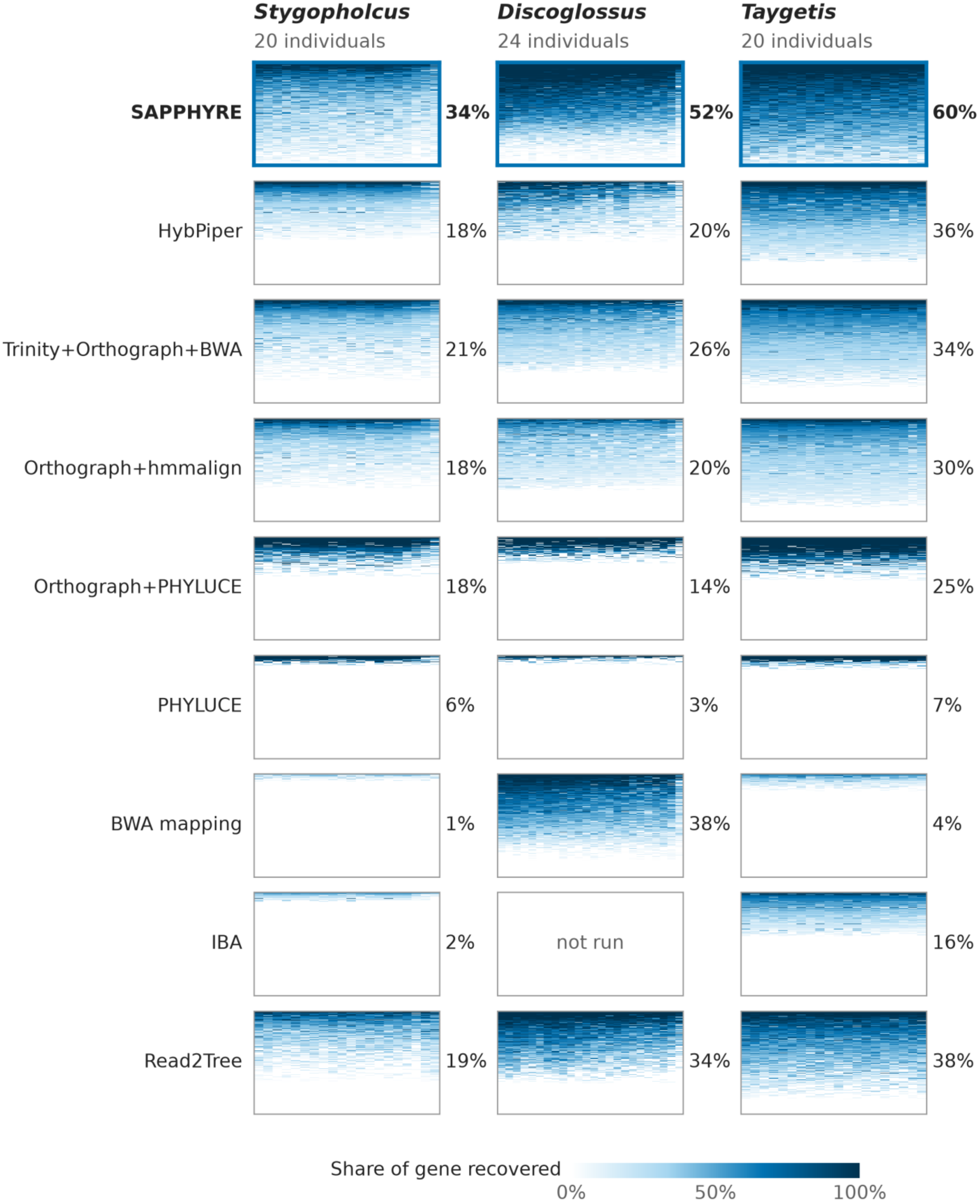


Supplementary Figure S1. Gene-by-individual matrices for *Stygopholcus*, *Discoglossus* and *Taygetis*, as in Figure 3.

### Supplementary Figure S2

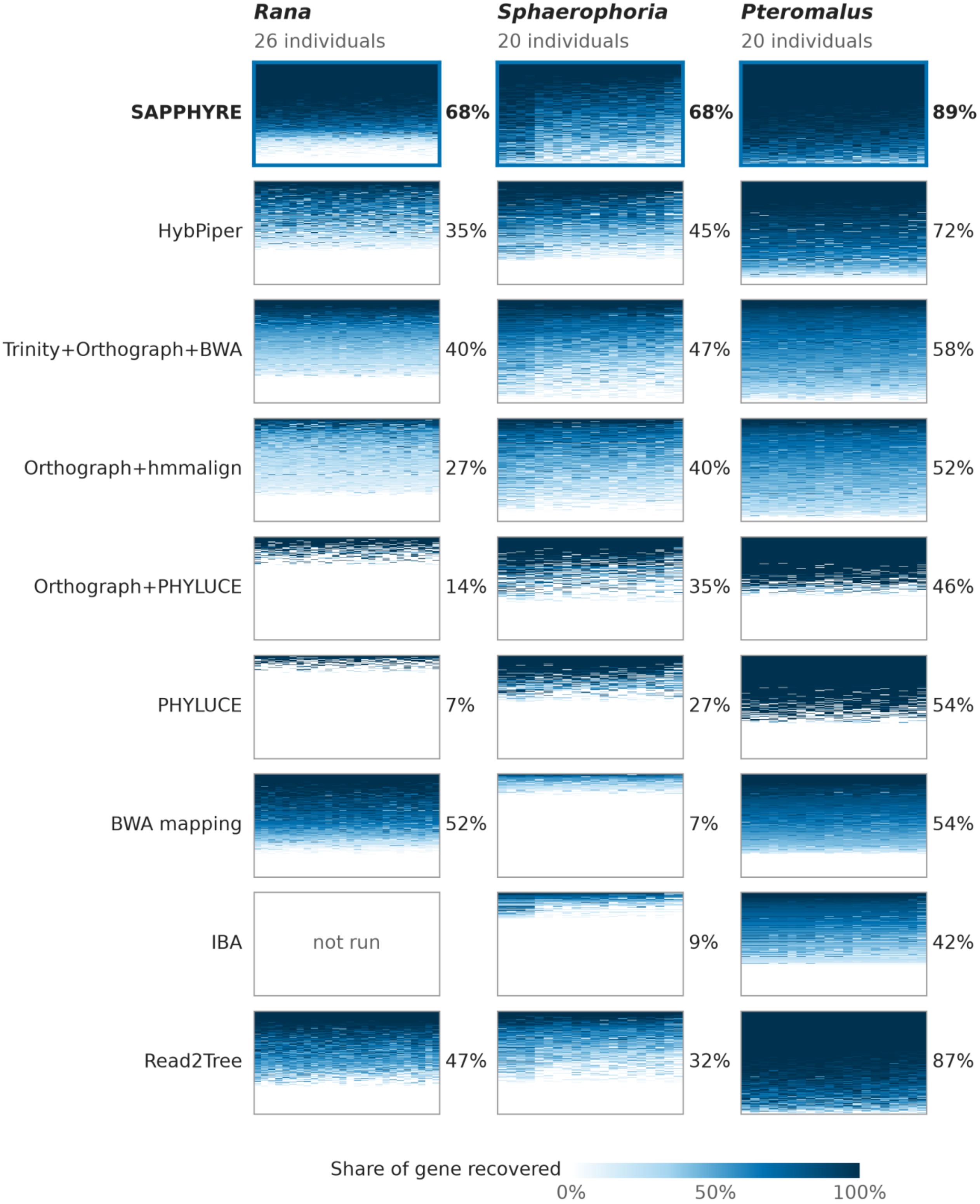



Supplementary Figure S2. Gene-by-individual matrices for *Rana*, *Sphaerophoria* and *Pteromalus*, as in Figure 3.

### Supplementary Figure S3

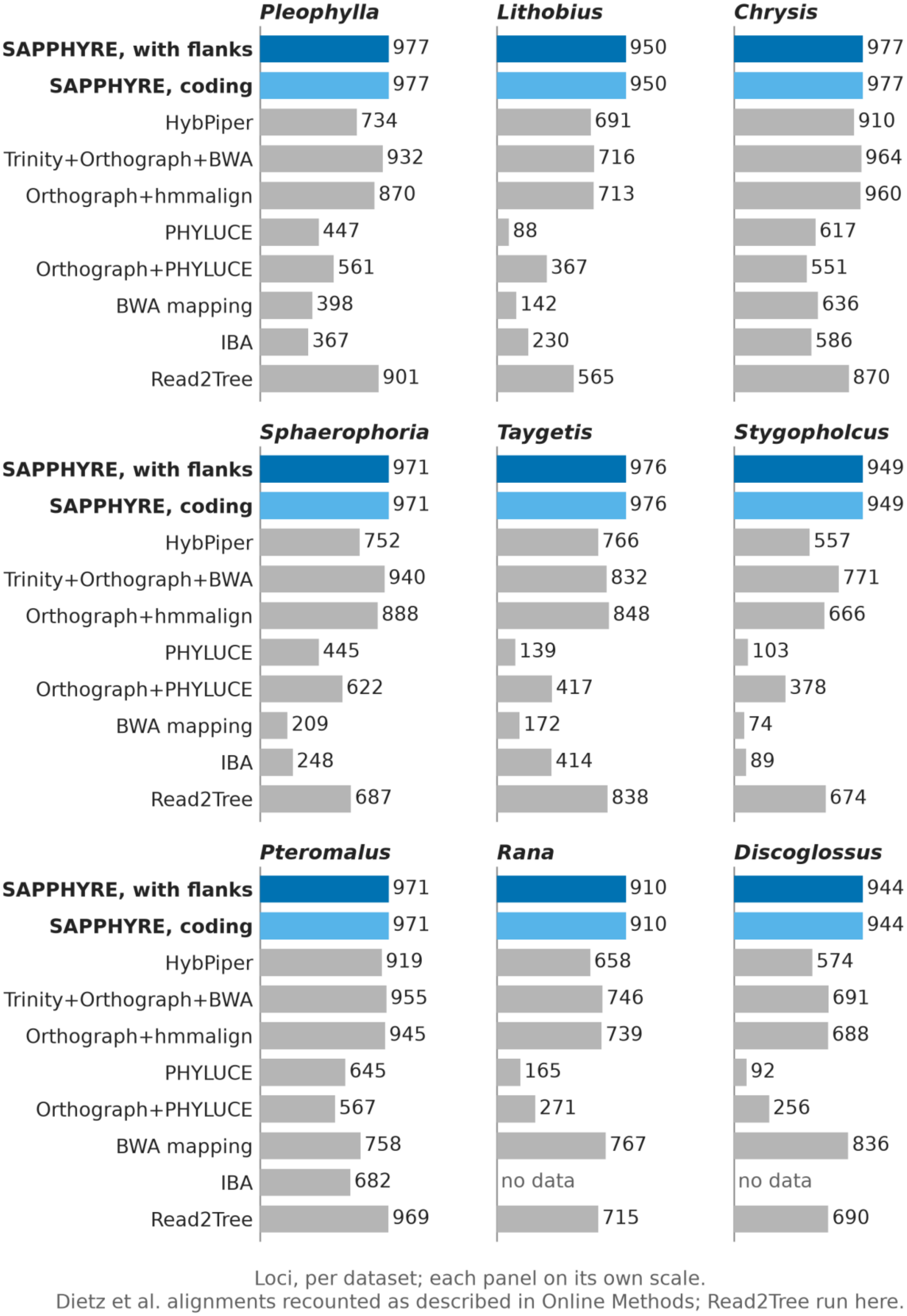


Supplementary Figure S3. Loci in each of nine datasets, as in Figure 2B.

### Supplementary Figure S4

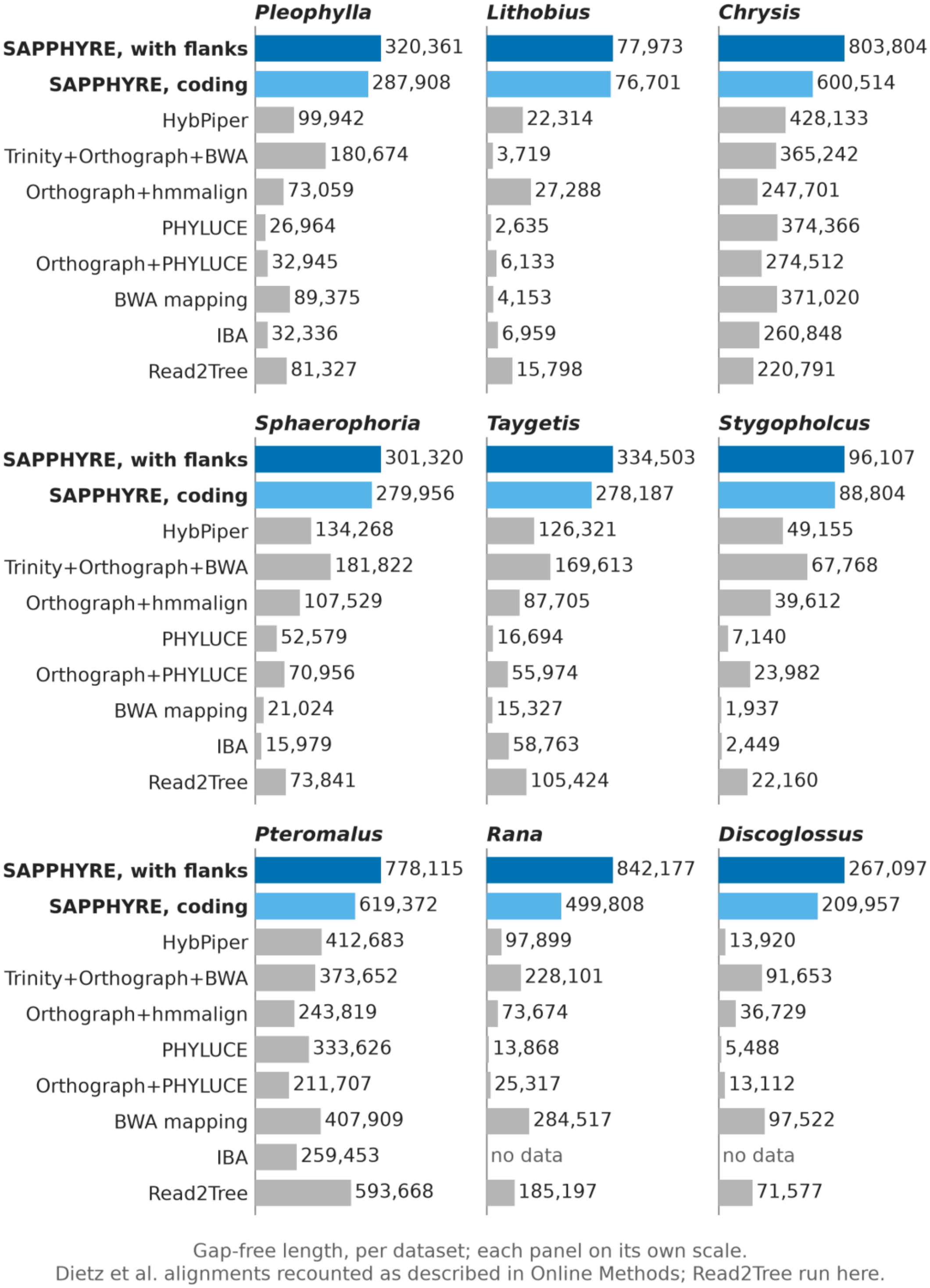



Supplementary Figure S4. Gap-free alignment length in each of nine datasets, as in Figure 2B.

### Supplementary Figure S5

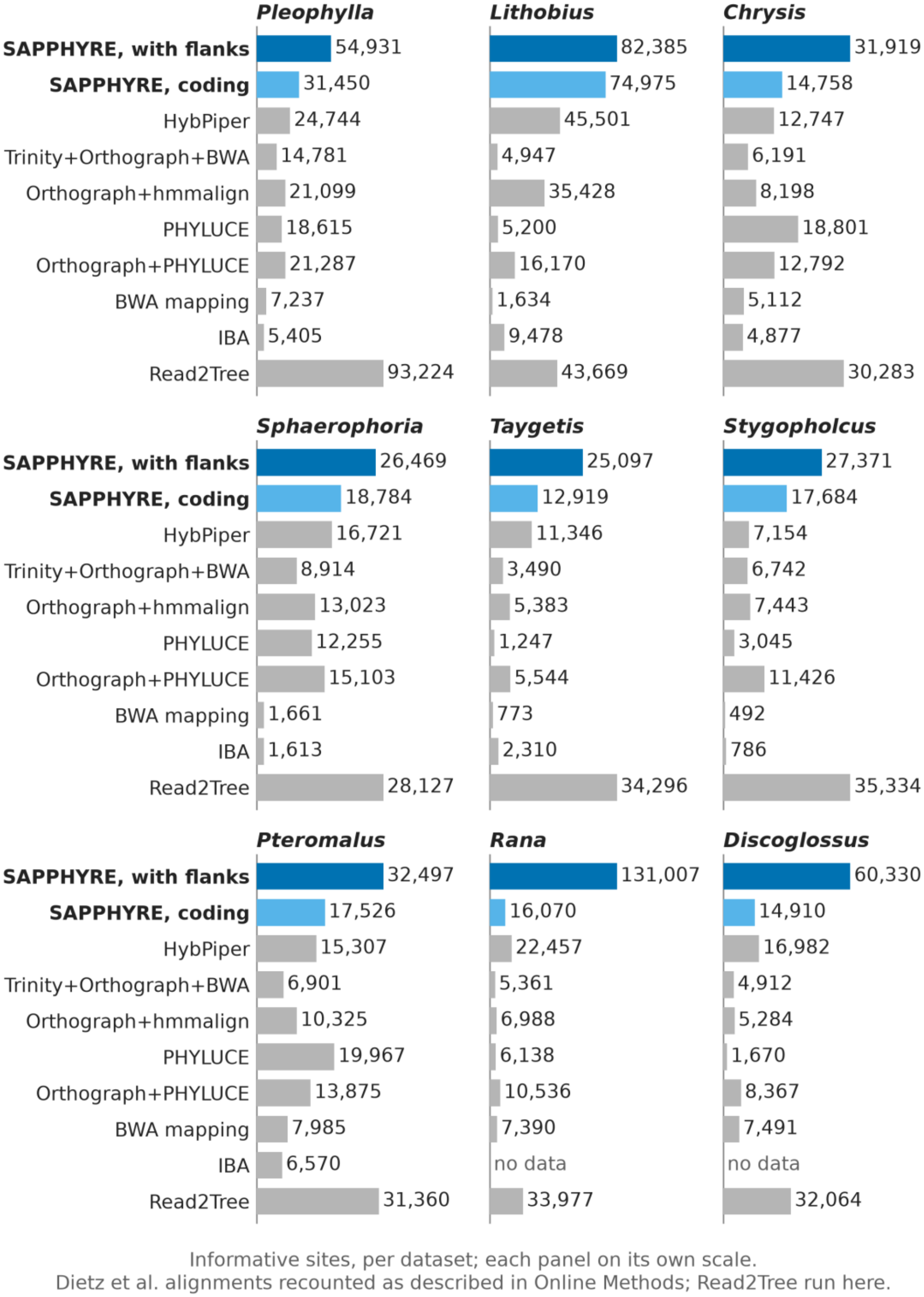


Supplementary Figure S5. Total informative sites, in columns held by at least three individuals, in each of nine datasets, as in Figure 2B.

### Supplementary Figure S6

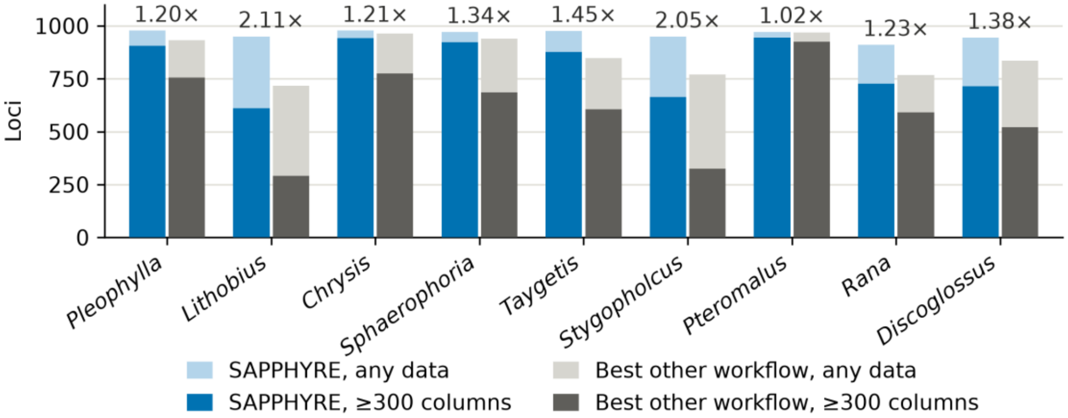


Supplementary Figure S6. Loci recovered in nine datasets under a minimum-length threshold. Light bars give loci with any aligned data and dark bars loci with at least 300 alignment columns held by three or more individuals, for SAPPHYRE and the best other workflow in each dataset, chosen separately at each threshold. Numbers give SAPPHYRE’s ratio to that workflow at 300 columns. Values are in Supplementary Table S16.

### Supplementary Figure S7

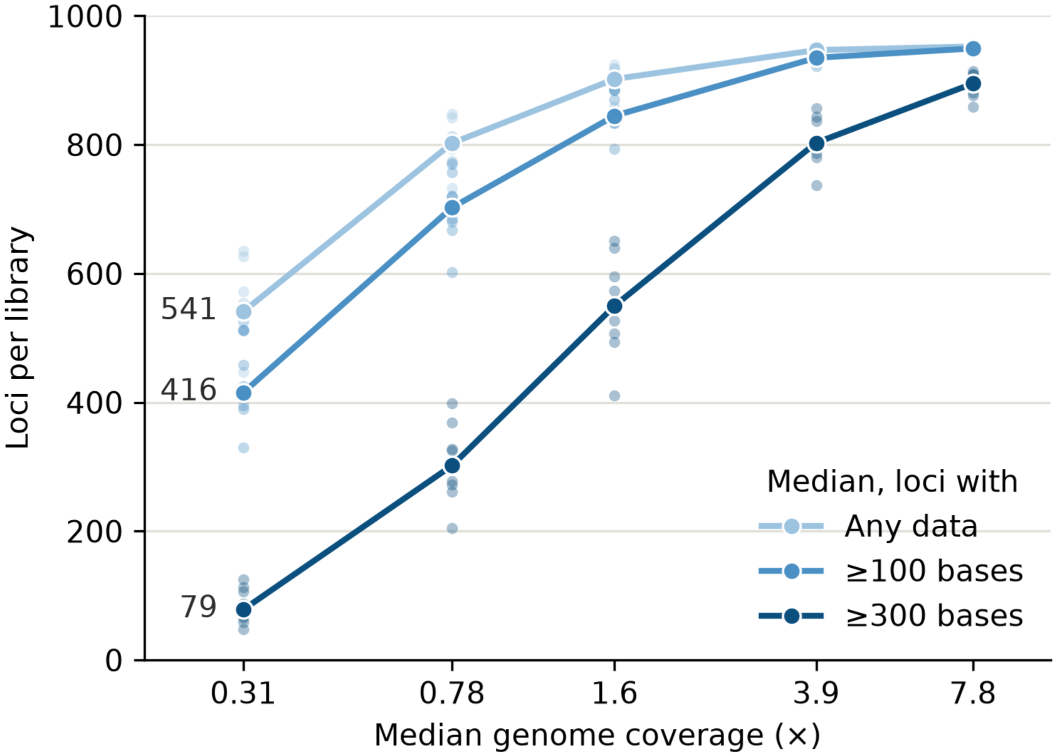


Supplementary Figure S7. SAPPHYRE loci per *Pleophylla* genome library at reduced coverage under minimum-length thresholds. Lines give the median of the eight degraded libraries for loci with any data, at least 100 coding bases and at least 300 coding bases; points give single libraries. Coverage is the median estimated genome coverage of each read-pair subsample, and numbers give the medians at 0.31×. Values are in Supplementary Table S16.
